# CMG2 links extracellular sensing to cytoskeletal control of lymphatic capillary junctions

**DOI:** 10.64898/2026.12.03.771008

**Authors:** Lucie Bracq, Samuele Metti, Audrey Chuat, Béatrice Kunz, Laurence Abrami, Nathalie Brandenberg, Amelie Sabine, Tatiana V. Petrova, F. Gisou van der Goot

## Abstract

Efficient tissue drainage demands that lymphatic capillaries be permeable enough to take up fluid and robust enough to stay intact, yet how extracellular cues specify this absorptive state is unknown. Here we identify Capillary Morphogenesis Gene 2 (CMG2), a cell-surface receptor mutated in Hyaline Fibromatosis Syndrome (HFS), as a cell-intrinsic regulator of lymphatic capillaries. CMG2-deficient mice show short intestinal lacteals lacking tip-cell filopodia, delayed lymphatic valve development, and strongly diminished lymph flow in the limb. In cultured lymphatic endothelial cells, CMG2 sustains VEGFC–VEGFR3 signaling, while in the skin its loss leaves dermal lymphatic capillaries without button junctions. CMG2 is known to switch from a Talin–Vinculin–Actin-associated to a RhoA-recruiting state upon ligand binding. In knock-in mice, the HFS variant C218R, unable to reach this state, loses button junctions, whereas the constitutively RhoA-recruiting W396L preserves them. CMG2 thus couples extracellular sensing to cytoskeletal organization to specify lymphatic absorptive function.

---

Water and plasma proteins continuously leak from blood vessels into surrounding tissues under hydrostatic pressure, while cells deposit extracellular matrix (ECM) components and signaling molecules into the interstitial space. Clearing excess fluid and macromolecular material is essential to maintain tissue architecture and function, and is mainly performed by the lymphatic vasculature, which returns it to the blood circulation^1,2^.

Interstitial fluid uptake occurs at lymphatic capillaries, the most distal part of the network. Absorbed material then drains into collecting vessels for transport to lymph nodes and the blood^1,2^. Classical studies proposed that fluid enters through flap-like openings formed by overlapping adjacent LECs and stabilized by discontinuous button-like junctions^3^. However, recent live imaging suggests a more dynamic model in which these endothelial overlaps undergo continuous CDC42-dependent cytoskeletal remodeling allowing lymphatic capillaries to accommodate fluctuating interstitial fluid loads while maintaining permeability and mechanical resilience, with button junctions representing a state within a dynamic spectrum of junctional architectures^4^. In contrast, the continuous and highly stable zipper junctions are found in much less permeable lymphatic collecting vessels and blood vessels^3–7^. While it is known that lymphatic capillary growth and permeability rely on VEGFC-VEGFR3 signaling^8–11^, how specialized capillary LEC junctional architecture, including button junctions, forms and is maintained remains unclear.

In addition to transport of interstitial fluids, the capacity of tissues to maintain homeostasis despite continuous mechanical perturbation also requires coordinated regulation of extracellular composition and intracellular cytoskeletal dynamics. Rapidly renewing tissues such as the intestine offer striking examples where lymphatic capillaries stay dynamic throughout adult life. Intestinal lacteals, the lymphatic capillaries present in every intestinal villus, bear tip cells that extend actin-rich filopodia to explore the microenvironment and guide vessel growth and remodeling^9,12–14^. How LECs adapt their morphology to extracellular cues, a process requiring integration of extracellular composition with cytoskeletal organization^8,9,15,16^, remains poorly understood.

Monogenic human diseases offer a rare window into such mechanisms, since disruption of a single gene exposes the function of its product in vivo. Hyaline Fibromatosis Syndrome (HFS) is a rare autosomal recessive disorder^17–19^. While the visible hallmark of the disease is progressive ECM accumulation, severe forms of HFS are associated with intestinal lymphangiectasia, recurrent diarrhea and protein-losing enteropathy, raising the possibility of defective lymphatic function^20–22^. Interestingly, ECM accumulation preferentially arises at sites of repetitive mechanical stress (joints, gums, skin, pressure points), suggesting that impaired adaptation to tissue deformation may contribute to pathology^19,23,24^.

HFS is caused by loss-of-function mutations in Capillary Morphogenesis Gene 2 (CMG2, also known as ANTXR2)^17,18^, a type I transmembrane receptor first identified in a screen for genes upregulated during capillary endothelial morphogenesis in vitro^25,26^. It is however best known as the principal cellular receptor for anthrax toxin^23^. CMG2 was found to bind extracellular matrix components, such as laminin and collagens IV and VI^25,27^, and contributes to ECM homeostasis by mediating intracellular collagen VI degradation^27–29^. CMG2 was also found to couple ligand engagement to cytoskeletal signaling by switching between mutually exclusive states: in the ligand-free state, CMG2 binds the actin cytoskeleton through talin and vinculin^30^, whereas ligand binding triggers src-dependent release of talin and recruitment of the small GTPase RhoA and its effectors (the formin mDia and myosin light chain) to drive cytoskeletal remodeling^30^. Consistent with this, the same switch controls oriented-cell division in the zebrafish epiblast^31^ and is required for intracellular collagen VI degradation in human fibroblasts^30^. CMG2 is further required for Wnt-dependent replenishment of Lgr5⁺ intestinal stem cells during injury-induced regeneration^32^. Together, these observations position CMG2 as a potential molecular link between extracellular composition sensing and the adaptive cellular responses that preserve tissue architecture.

Here we investigate CMG2 in lymphatic vessel biology using genetic mouse models, quantitative functional imaging across tissues, and cellular mechanistic approaches. We identify CMG2 as a cell-intrinsic regulator of lymphatic capillary morphogenesis, where it promotes VEGFC-VEGFR3 signaling, tip-cell filopodia, and button junction organization. To dissect the mechanism, we used two HFS mutations with opposite effects on receptor state: C218R, which impairs transmission of extracellular cues and remains actin-bound, and W396L, which disrupts the actin-associated complex and constitutively engages RhoA^30^. Knock-in mice carrying either of these mutations show that CMG2 controls button junction formation through its ligand-induced RhoA recruiting capacity. Our findings reveal how extracellular cues lead to cytoskeletal adaptation to shape lymphatic capillary organization, identifying CMG2 as the receptor that coordinates this process. By linking lymphatic fluid clearance to matrix homeostasis, these findings offer a new perspective on tissue homeostasis at sites of mechanical stress and the pathology in Hyaline Fibromatosis Syndrome.

## RESULTS

### CMG2 is enriched in lymphatic capillary endothelial cells and promotes VEGFC-induced signaling

To investigate the role of CMG2 in the lymphatic system, we first examined its expression across endothelial populations using a publicly available single-cell RNA sequencing dataset of mouse mesentery^33^. Unsupervised clustering identified distinct lymphatic and blood endothelial cell populations, together with several non-endothelial cell types (Fig. 1a). Further analysis of the lymphatic endothelial compartment revealed six transcriptionally distinct populations, including capillary, pre-collecting, collecting, valve, proliferating and interferon-responsive lymphatic endothelial cells (LECs) (Fig. 1b). Interestingly, although CMG2 was initially described as a blood capillary morphogenesis-associated protein, Cmg2 expression was extremely low in blood endothelial cells (BECs), as well as in LYVE1⁻ pre-collecting, collecting and valve LEC populations (Fig. 1c–e). In contrast, *Cmg2* was strongly enriched in LYVE1⁺ lymphatic capillary endothelial cells, (Fig. 1d,e; Extended Fig. 1) as well as in fibroblasts (Fig. 1c). This highly skewed expression pattern within the lymphatic vasculature (Fig. 1g) suggests that CMG2 may exert a preferential function in capillaries of the lymphatic system.

**Figure 1.**
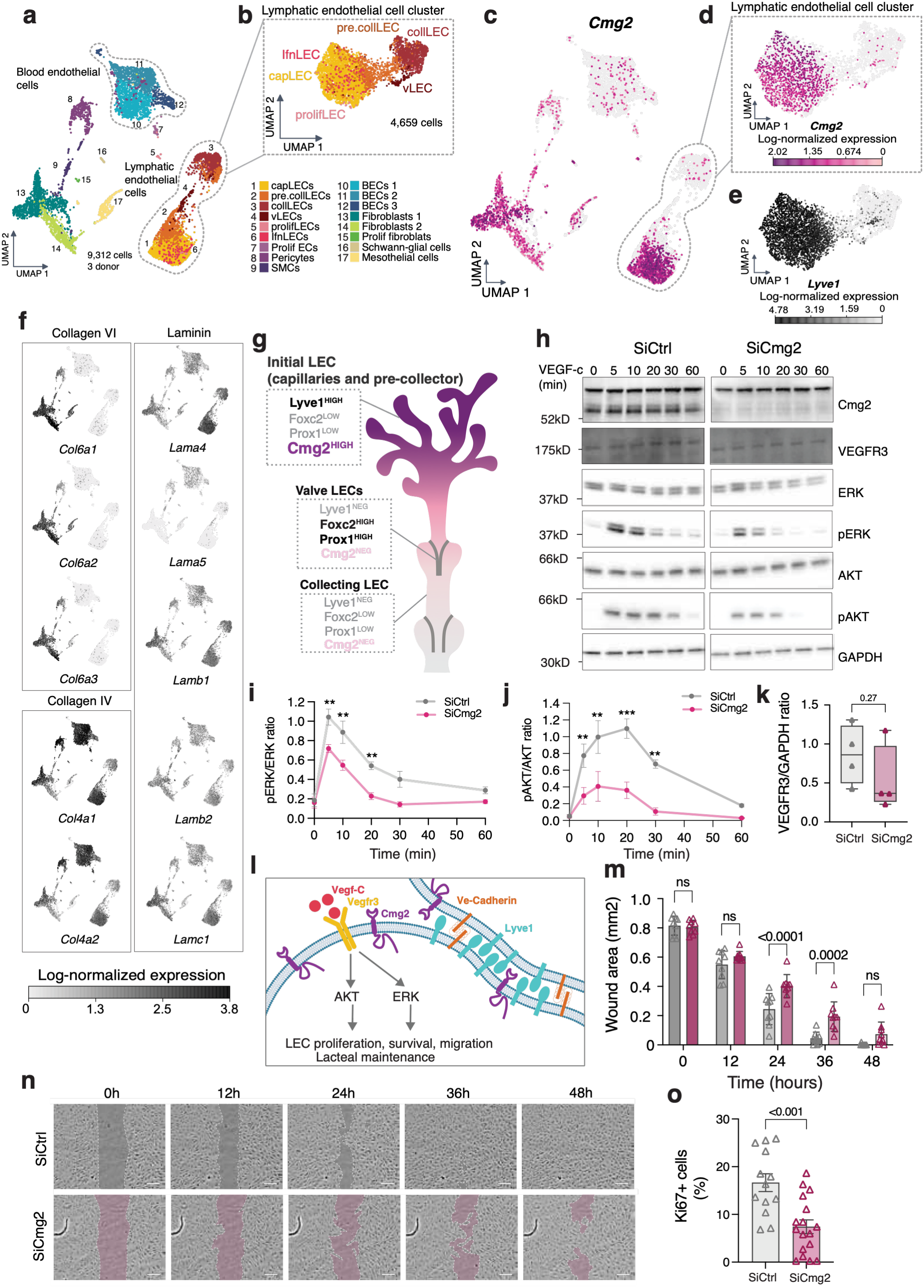
CMG2 is enriched in lymphatic capillary endothelial cells and promotes VEGFC-induced signaling. (**a**) UMAP visualization of 9,312 cells from three donors in a publicly available single-cell RNA-sequencing dataset of mouse mesentery^33^. Seventeen cell clusters were identified, including lymphatic endothelial cells (LECs), blood endothelial cells (BECs), fibroblasts and other mesenteric cell populations. (b) UMAP visualization of the lymphatic endothelial cell compartment (4,659 cells), identifying six transcriptionally distinct LEC populations: capillary LECs (capLECs), pre-collecting LECs (pre.collLECs), collecting LECs (collLECs), valve LECs (vLECs), proliferating LECs (prolifLECs) and interferon-responsive LECs (IfnLECs). (**c**) UMAP visualization of *Cmg2* expression across the mesenteric cell populations identified in (a). Color intensity represents log-normalized gene expression. (**d,e**) UMAP visualization of (d) *Cmg2* and (e) *Lyve1* expression within the lymphatic endothelial cell compartment. Color intensity represents log-normalized gene expression. (**f**) UMAP visualization of the expression of extracellular matrix components in the mesenteric dataset, including collagen VI (*Col6a1*, *Col6a2*, *Col6a3*), collagen IV (*Col4a1*, *Col4a2*) and laminin chains (*Lama4*, *Lama5*, *Lamb1*, *Lamb2*, *Lamc1*). Color intensity represents log-normalized gene expression. (**g**) Schematic representation of *Cmg2* expression across lymphatic endothelial cell populations, illustrating its enrichment in LYVE1-high capillary LECs and low expression in collecting and valve LECs. (**h**) Representative Western blot analysis of CMG2, VEGFR3, total and phosphorylated ERK (pERK), and total and phosphorylated AKT (pAKT) in LECs transfected with control siRNA (siCtrl) or CMG2-targeting siRNA (siCmg2) and stimulated with VEGFC for the indicated times. GAPDH was used as a loading control. (**i,j**) Quantification of VEGFC-induced phosphorylation of (i) ERK and (j) AKT, expressed as the ratio of phosphorylated to total protein levels. Data are presented as mean ± SEM from four independent experiments. (**k**) Quantification of total VEGFR3 protein abundance normalized to GAPDH in control and CMG2-silenced LECs before VEGFC stimulation. n=4 independent experiments. (**l**) Schematic representation of the proposed contribution of CMG2 to VEGFC–VEGFR3 signaling in lymphatic endothelial cells. CMG2 promotes VEGFC-induced AKT and ERK activation, supporting endothelial cellular responses associated with lymphatic capillary maintenance. (**m**) Quantification of wound area over time in the wound-healing assay shown in (n). n=9 replicates from three independent experiments. (**n**) Representative time-lapse images of wound closure in control and CMG2-silenced HDLECs over 48 hours. (**o**) Quantification of the percentage of Ki67-positive HDLECs following control or CMG2 siRNA transfection. At least 12 replicates from three independent experiments.

CMG2 binds extracellular matrix component such as laminin, collagen IV and VI and contributes to ECM homeostasis by mediating intracellular collagen VI degradation^27–29^. Analysis of the same dataset showed that collagen VI chains (Col6a1, Col6a2 and Col6a3) were lowly expressed and even absent from lymphatic capillary endothelial cells (Fig. 1f). In contrast, collagen IV and laminin were expressed by these cells (Fig. 1f). Although these transcriptional patterns do not exclude interactions with extracellular matrix proteins supplied by neighbouring cells, minimal overlap of collagen VI (COLVI) and Cmg2 transcripts suggests COLVI-independent functions for CMG2 in lymphatic capillaries.

Growth, maintenance and regeneration of lymphatic capillaries is under the control of VEGFC–VEGFR3 signaling^8,34^. VEGFR3 is expressed weakly in blood and significantly higher in lymphatic endothelial cells during embryonic development, and its expression becomes largely restricted to LECs in the adult, with particularly high levels in lymphatic capillaries^33,35,36^ (Extended Fig. 1). We therefore investigated whether CMG2 contributes to VEGFC-induced signaling. CMG2 was depleted by siRNA in primary human dermal lymphatic endothelial cells (HDLECs), followed by VEGFC stimulation. CMG2 knockdown strongly reduced VEGF-C-induced phosphorylation of AKT and ERK, two major downstream effectors of VEGFR3 signaling (Fig. 1h-j). This was not due to a decrease in receptor abundance since VEGFR3 levels were not significantly affected, but to the reduced signaling response (Fig. 1h,k). Consistent with these observations, overall abundance of VEGFC, VEGFR3 were similar in duodenal and lung tissues from Cmg2 knockout (KO) compared to those of control mice (Extended Fig. 2a,b). Together, these findings indicate that CMG2 acts as a positive regulator of VEGFC-induced signaling in LECs.

This led us to investigate whether impaired VEGFC responsiveness was accompanied by alterations in endothelial cell behaviour (Fig. 1l). In a wound-healing assay, CMG2-silenced HDLECs exhibited delayed wound closure compared with control cells (Fig. 1m,n). Furthermore, CMG2 depletion significantly reduced the proportion of proliferating Ki67-positive cells (Fig. 1o). Since wound closure depends on both endothelial migration and proliferation, these experiments do not distinguish the respective contributions of these processes. Nevertheless, they demonstrate that CMG2 depletion compromises endothelial responses associated with VEGFC-dependent growth and remodeling. Collectively, these results identify CMG2 as a capillary-specific positive regulator of VEGFC-induced AKT and ERK signaling in lymphatic endothelial cells and suggest that CMG2 contributes to the cellular processes required for lymphatic capillary maintenance.

### CMG2 is required for lymphatic vessel architecture and maturation

To investigate the physiological consequences of CMG2 deficiency on lymphatic vessel organization, we used our previously characterized mouse Cmg2 knockout model of hyaline fibromatosis syndrome (HFS), which recapitulates the extracellular matrix accumulation and intestinal abnormalities observed in patients^27,32,37^.

Given the contribution of Cmg2 in VEGFC signaling in lymphatic capillary endothelial cells and the strong intestinal disorders observed in HFS patients, we first examined intestinal lacteals. These are in a persistently dynamic state compared to most lymphatic vessels under homeostatic conditions due to continuous endothelial cell turnover and remodeling^9,12,13^. Whole-mount LYVE1 immunostaining of adult intestinal villi revealed marked lacteal atrophy accompanied by vessel dilatation in the gut of Cmg2 KO mice compared with wild-type (WT) littermates (Fig. 2a-c, Extended Fig. 3a-c) without detectable changes in overall villus diameter (Extended Fig. 3a,d), indicating a selective lymphatic defect rather than a broader structural alteration of the villus.

**Figure 2.**
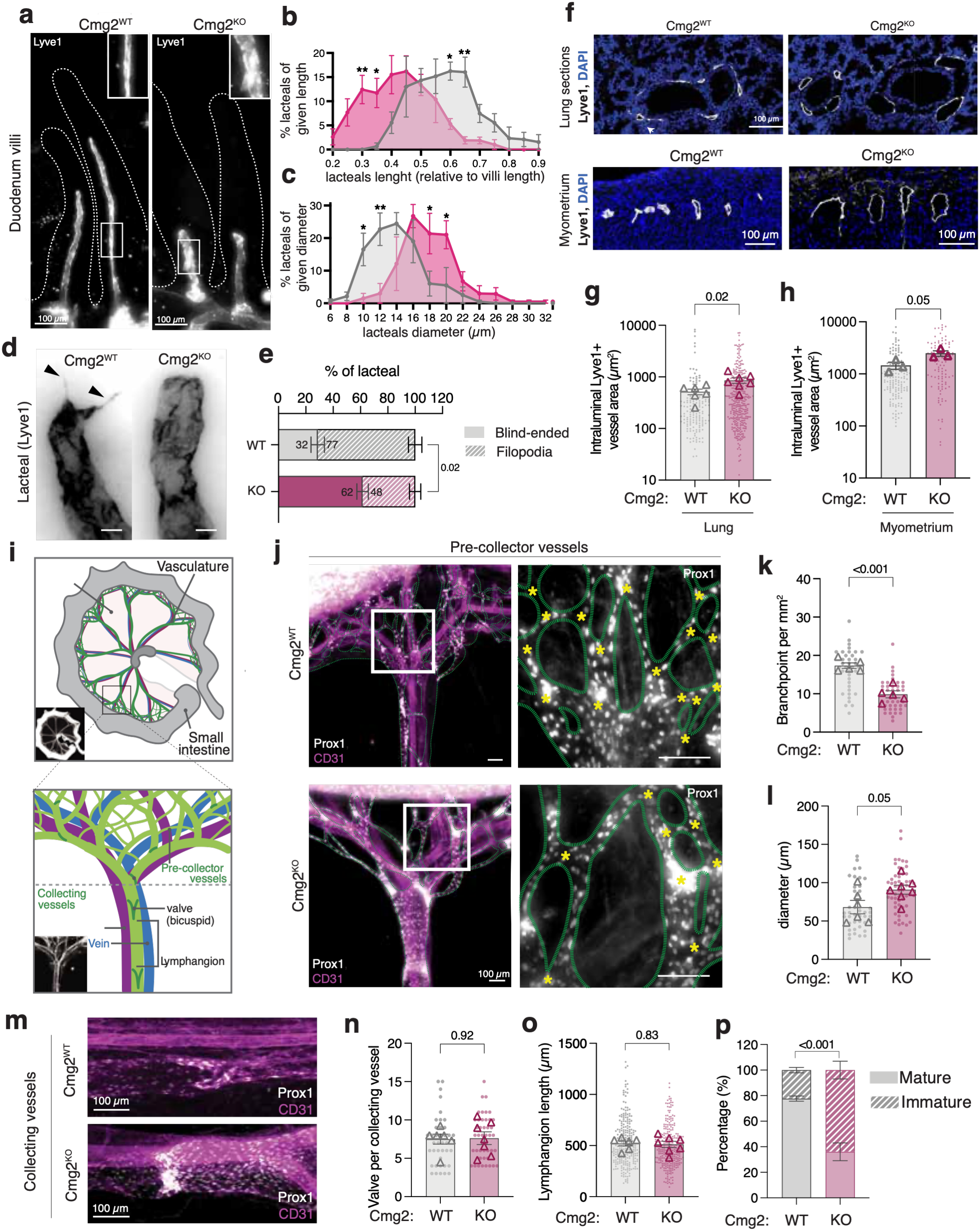
CMG2 is required for lymphatic vessel architecture, lacteal maintenance and valve maturation. **(a)** Representative whole-mount immunostaining of duodenal villi from adult *Cmg2* WT and *Cmg2* KO mice showing lacteal shortening and dilatation upon CMG2 deletion. Lacteals were stained for LYVE1 (white). Dashed lines indicate villus boundaries. Scale bars, 100 µm. **(b,c)** Distribution of (b) lacteal length expressed relative to villus length and (c) lacteal diameter (µm) in *Cmg2* WT and *Cmg2* KO mice. At least four mice per genotype and 30 measurements per mouse. **(d)** Representative whole-mount images of LYVE1-positive intestinal lacteal tips in *Cmg2* WT and *Cmg2* KO mice, illustrating the presence of filopodial extensions in control lacteals and blunt-ended morphology in CMG2-deficient lacteals. Scale bars, 10 µm. **(e)** Quantification of lacteal tip morphology, classified as filopodia-bearing or blunt-ended, in *Cmg2* WT and *Cmg2* KO mice. Three mice per genotype; the numbers of lacteals analyzed are indicated in the panel. **(f)** Representative immunofluorescence images of lymphatic vessels in new born lung and adult uterine myometrium sections from *Cmg2*WT and *Cmg2* KO mice. Lymphatic vessels were stained for LYVE1 and nuclei counterstained with DAPI. Scale bars, 100 µm. **(g-h)** Quantification of LYVE1-positive intraluminal lymphatic vessel area (µm²) in (g) lung and (h) uterine myometrium sections from *Cmg2* WT and *Cmg2* KO mice. **(i)** Schematic representation of the mesenteric vascular network, indicating the organization of pre-collecting and collecting lymphatic vessels, lymphangions and intraluminal valves. **(j)** Representative whole-mount immunofluorescence images of mesenteric pre-collecting lymphatic vessels from newborn (P0) *Cmg2* WT and *Cmg2* KO mice. Vessels were stained for PROX1 and CD31. Yellow asterisks indicate vessel branchpoints. Green dotted lines outline lymphatic vessels. Scale bars, 100 µm. **(k)** Quantification of mesenteric pre-collecting lymphatic vessel branchpoints per mm². Five mice per genotype and at least five measurements per mouse. **(l)** Quantification of mesenteric collecting lymphatic vessel diameter (µm). At least six mice per genotype and five measurements per mouse. **(m)** Representative whole-mount immunofluorescence images of mesenteric collecting lymphatic vessels from newborn (P0) *Cmg2* WT and *Cmg2* KO mice, stained for PROX1 and CD31. Scale bars, 100 µm. **(n)** Quantification of the number of lymphatic valves per collecting vessel. At least six mice per genotype and five measurements per mouse. **(o)** Quantification of lymphangion length (µm) in mesenteric collecting lymphatic vessels. At least six mice per genotype and 18 measurements per mouse. **(p)** Quantification of the proportion of mature and immature mesenteric lymphatic valves in newborn *Cmg2* WT and *Cmg2* KO mice. Mature valves were identified by their characteristic V-shaped morphology, whereas immature valves displayed a ring-shaped configuration. At least six mice per genotype.

Lacteal growth and maintenance require sustained filopodia-mediated migration and continuous regeneration driven by VEGFC–VEGFR3 signaling, through the Notch ligand DLL4^12^. In control mice, as expected most lacteals displayed prominent tip-cell filopodia (Fig. 2d,e). In Cmg2 KO mice, however most lacteals showed blunt ends devoid of filopodial extensions (Fig. 2d,e), consistent with the reduced lacteal length (Fig. 2a-c), as well as the reduced VEGFC responsiveness observed following CMG2 knockdown in vitro (Fig. 1h-o). These alterations were not due to changes in the surrounding smooth muscle network^38^. α-Smooth muscle actin immunostaining indeed showed no detectable differences in smooth muscle fibber length, alignment or organization in Cmg2 KO relative to control mice (Extended Fig. 3e,f). Thus, CMG2 is required for maintenance of intestinal lacteals.

Lymphatic vessels can also be exposed to dynamic physiological demands in tissues other than the intestine, such as the uterus and lung, which undergo continuous remodeling in response to hormonal fluctuations or mechanical constraints, respectively. We therefore investigated whether the lymphatic defects observed in the lacteals extend to these other dynamic lymphatic beds. Immunohistological analysis of lung and uterine myometrium sections revealed enlarged LYVE1-positive lymphatic vessels in Cmg2 KO mice compared with WT littermates (Fig. 2f–h).

Altogether, these findings support a conserved role for CMG2 in maintaining lymphatic capillary architecture in tissues subjected to sustained physiological remodeling.

We next determined whether these abnormalities arise during lymphatic development. We examined the mesenteric lymphatic vasculature of newborn mice (P0), when the lymphatic network is anatomically established but still requires maturation^39^. Whole-mount imaging of the mesenteric lymphatic network revealed that loss of *Cmg2* leads to reduced branching of pre-collecting lymphatic vessels, when compared with WT littermates (Fig. 2i–k), as well as dilatation of mesenteric collecting vessels (Fig. 2l,m). In addition to vessel patterning, maturation of collecting lymphatic vessels involves the formation of intraluminal valves to ensure unidirectional lymph flow^36,40–44^. Examination of valve organization in newborn mesenteric collecting vessels (Fig. 2m) showed that the number of valves per collecting vessel and the length of lymphangions were comparable between Cmg2 KO and WT mice (Fig. 2n,o). In contrast, valve maturation was delayed in Cmg2 KO mice, with a substantial proportion of valves exhibiting an immature ring-shaped configuration (Fig. 2p), compared to WT mice in which the majority of valves displayed the characteristic mature V-shaped morphology.

Together, these findings demonstrate that CMG2 contributes to both the establishment and the maintenance of lymphatic vessel architecture and network. Its absence is associated with defective lacteal maintenance, widespread vessel dilatation, reduced pre-collecting vessel branching and delayed valve maturation during development. Interestingly, while *Cmg2* is predominantly expressed in lymphatic capillary endothelial cells (Fig. 1), structural abnormalities extend to collecting vessels and valves, where *Cmg2* expression is minimal to absent.

### CMG2 controls collecting lymphatic vessel contractility

The observation that CMG2 deficiency affects multiple compartments of the lymphatic vasculature beyond its site of expression raises the possibility that alterations originating in the capillary compartment, in particular fluid drainage from surrounding tissue, may influence downstream lymphatic vessel function. To test this hypothesis, we assessed lymphatic function *in vivo* using microlymphangiography of the popliteal collecting lymphatic vessels^45^. This well-established approach allows to quantify drainage dynamics under physiological conditions but also monitor rhythmic contractions in the lymphatic collecting vessel which propel lymph, the unidirectional flow being ensured by intraluminal valves.

Briefly, mice were anesthetized and FITC-dextran was injected intradermally into the footpad as a fluorescent tracer, followed by a small surgical incision to expose the popliteal collecting lymphatic vessel. Mice were then placed under a fluorescence microscope, and lymphatic tracer uptake and vessel filling were monitored over time (Fig. 3a). In *Cmg2* WT mice, the popliteal vessel filled up with FITC fluorescence within a few minutes after injection (Extended Video 1). In contrast, popliteal lymphatic vessels of Cmg2 KO mice remained devoid of detectable fluorescence even after 30 minutes of acquisition (Extended Video 2), indicating severely impaired tracer drainage from the footpad. Mechanical stimulation of the footpad enabled tracer uptake allowing visualization of collecting-vessel dynamics (Extended Videos 3–5, Fig. 3b).

**Figure 3.**
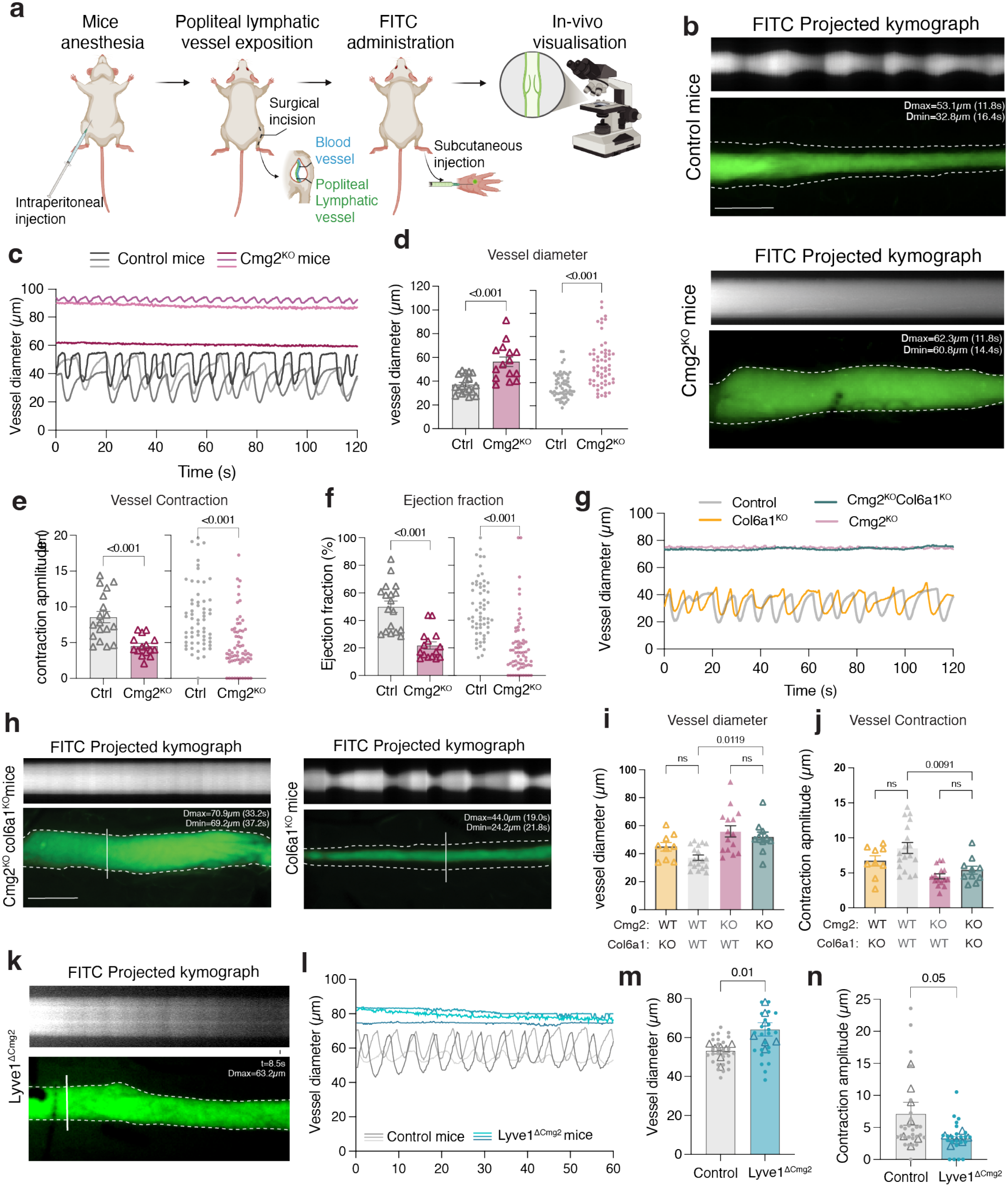
CMG2 is required for collecting lymphatic vessel contractility independently of collagen VI. **(a)** Schematic representation of the in vivo popliteal lymphatic vessel microlymphangiography protocol. **(b)** Representative FITC fluorescence kymographs and image of popliteal collecting lymphatic vessels from control and *Cmg2* KO mice, illustrating rhythmic vessel contractions in controls and strongly attenuated contractions in CMG2-deficient mice. Maximum (Dmax) and minimum (Dmin) vessel diameters and their corresponding acquisition times are indicated. **(c)** Representative time courses of popliteal collecting lymphatic vessel diameter (µm) in control and *Cmg2* KO mice. Three acquisitions per mouse. **(d–f)** Quantification of (d) contraction amplitude (µm), (e) vessel diameter (µm) and (f) ejection fraction (%) in control and *Cmg2* KO mice. For each genotype, at least 15 mice were analyzed, with at least three measurements per mouse. Triangle represent mice mean and dots individual vessel measurment. **(g)** Representative time courses of popliteal collecting lymphatic vessel diameter (µm) in control, *Col6a1* KO, *Cmg2* KO and *Cmg2;Col6a1* double-knockout mice. **(h)** Representative FITC fluorescence kymographs of popliteal collecting lymphatic vessels from *Col6a1* KO and *Cmg2;Col6a1* double-knockout mice. Maximum and minimum vessel diameters and their corresponding acquisition times are indicated. **(i,j)** Quantification of (i) collecting lymphatic vessel diameter (µm) and (j) contraction amplitude in control, *Col6a1* KO, *Cmg2* KO and *Cmg2;Col6a1* double-knockout mice. At least 10 mice per genotype and three measurements per mouse. The control group, which includes WT animals from the *Cmg2* KO, Col6a1 KO and double-knockout mouse strains, and the *Cmg2* KO data are also represented in (d,e). **(k)** Representative FITC fluorescence kymograph and image of a popliteal collecting lymphatic vessel from a *Lyve1Cre;Cmg2fl/fl* mouse (hereafter *Lyve1ΔCmg2*), illustrating reduced rhythmic contraction following deletion of *Cmg2* in the LYVE1 lineage. Maximum vessel diameter and the corresponding acquisition time are indicated. **(l)** Representative time courses of popliteal collecting lymphatic vessel diameter (µm) in *Lyve1Cre;Cmg2+/+* control and *Lyve1ΔCmg2* mice. Three acquisitions per mouse. **(m,n)** Quantification of (m) popliteal collecting lymphatic vessel diameter (µm) and (n) contraction amplitude (µm) in control and *Lyve1ΔCmg2* mice. Seven mice per genotype and at least three measurements per mouse.

The diameter of the popliteal collecting vessel was significantly increased in *Cmg2* KO mice (Fig. 3b–d), consistent with our observations in other lymphatic beds. Strikingly, the amplitude of vessel contraction was greatly reduced in *Cmg2* KO mice (Fig. 3b,e), resulting in a decreased ejection fraction (Fig. 3f). Thus, in *Cmg2* KO mice, fluid is inefficiently taken up and transported from the footpad to the popliteal collecting lymphatic vessel, which is enlarged and exhibits severely impaired contractile activity.

Given that valve integrity is essential for unidirectional lymphatic flow, we investigated whether the delayed valve maturation observed in newborn Cmg2 KO mice persisted into adulthood. Using Prox1-mOrange reporter mice, which enable visualization of lymphatic valve structures^46^, we found that adult Cmg2 KO collecting vessels contained morphologically mature valves that retained the ability to open and close (Extended Fig. 4; Extended Videos 6 and 7). Thus, the neonatal valve phenotype represents a developmental delay rather than a persistent defect in valve maturation. These observations show that in adult Cmg2KO mice collecting-vessel pumping is defective, while valves are normal.

A major reported function of CMG2 is the control of collagen VI homeostasis^27^. CMG2 loss indeed leads to extracellular collagen VI accumulation observable in 4- to 6-week-old mice in tissues such as skeletal muscle^37^ and the uterus^27^, two organs where we also observe pronounced lymphatic vessel dilatation (Fig. 2f). We examined whether collagen VI accumulates locally around affected lymphatic vessels, since excessive ECM could alter the mechanical environment surrounding collecting lymphatic vessels and thereby interfere with their contractility^47^. Immunostaining of whole-mount popliteal collecting vessels of 1- and 3-month-old mice showed no increase in collagen VI deposition around popliteal collecting vessels compared with controls (Extended Fig. 4c).

To more directly test the contribution of collagen VI, we generated Cmg2;Col6a1 double-knockout mice and performed microlymphangiography of the popliteal collecting lymphatic vessels, comparing double knockout mice to the corresponding single-knockout and control mice (Fig. 3g,h). *Col6* KO mice showed no significant differences in vessel diameter or contraction amplitude compared with control littermates (Fig. 3g,j; Extended Video 8). Importantly, removal of collagen VI in *Cmg2* KO mice did not rescue the *Cmg2*KO phenotypes: *Cmg2*;*Col6* double KO mice retained the vessel dilatation (Fig. 3i) and near-complete loss of contractility (Fig. 3g,h,j; Extended Video 9). Thus, collagen VI does not detectably accumulate around popliteal collecting vessels of *Cmg2* KO mice, and COL6 genetic ablation does not rescue vessel dilatation or contractile defect. Together, these findings establish that the lymphatic collecting vessel phenotype reflects a collagen VI-independent function of CMG2 in lymphatic vessel organization and function.

The above experiments were performed on the *Cmg2* germline knockout mice. We next investigated whether deletion of Cmg2 in lymphatic capillary endothelial cells would be sufficient to reproduce the collecting vessel phenotype. Given the preferential expression of Cmg2 in LYVE1-positive LECs (Fig. 1), we generated Lyve1Cre;Cmg2fl/fl mice (hereafter Lyve1^ΔCmg^^2^)^48^ and again performed microlymphangiography of popliteal collecting vessels. Deletion of *Cmg2* in the LYVE1 lineage was sufficient to reproduce the major functional abnormalities observed in the germline knockout animals, such as impaired fluid drainage (Fig. 3k,l; Extended Video 10), increased collecting-vessel diameter (Fig. 3l,m) and markedly reduced contractility (Fig. 3l,n) compared with *Lyve1*Cre;*Cmg2*+/+ littermate controls.

These findings establish that deficiency of CMG2 in lymphatic capillaries impairs collecting lymphatic vessel function in a collagen VI-independent manner. Combined with the preferential expression of *Cmg2* in lymphatic capillaries and its contribution to VEGFC-induced signaling in LECs, the *Lyve1^ΔCmg^*^2^ phenotype supports a model in which CMG2 activity contributes to both capillary maintenance and the function of downstream collecting vessels. Thus, CMG2 is a novel regulator of capillary lymphatic homeostasis whose effects extend beyond its predominant site of expression.

### CMG2 regulates lymphatic capillary junctional specialization through its RhoA-recruiting capacity

We next sought to explore the role of CMG2 in capillary LECs at the molecular level. Beyond growth factor signaling, lymphatic capillary function relies on a highly specialized endothelial junctional architecture that enables efficient fluid and macromolecule uptake from the surrounding tissues. Unlike collecting lymphatic vessels, which display continuous and stable zipper-like endothelial junctions, initial lymphatic capillaries possess highly dynamic button-like junctions whose organization depends on continuous remodeling of the actin cytoskeleton^4,6,7^. Given the previously described ability of CMG2 to interact with the actin cytoskeleton as well as actin regulators^30^, we wondered whether CMG2 contributes to lymphatic capillary junctional specialization. We made use of the mouse ear whole-mount model, which allows visualization of endothelial junction organization in intact lymphatic capillary beds^49^.

Whole-mount immunostaining for LYVE1 (lymphatic capillaries), CD31 (blood vessels) and VE-cadherin (endothelial cell-cell junctions) revealed striking differences in lymphatic endothelial cell-cell junction morphology between Cmg2 KO and WT mice (Fig. 4a). As expected, lymphatic capillaries in control mice predominantly displayed discontinuous VE-cadherin staining characteristic of button-like junctions (Fig. 4a,b, Extended Fig. 5a). In contrast, Cmg2 KO lymphatic capillaries exhibited a pronounced shift towards continuous zipper-like junctions (Fig. 4a,b), without altering the overall architecture of the dermal lymphatic network (Extended Fig. 5b-d). Thus, CMG2 is not required for the maintenance of gross lymphatic capillary network architecture in this tissue but the absence of Cmg2 profoundly alters its endothelial junctional organization, shifting capillary junctions from the specialized discontinuous state towards a continuous configuration.

**Figure 4.**
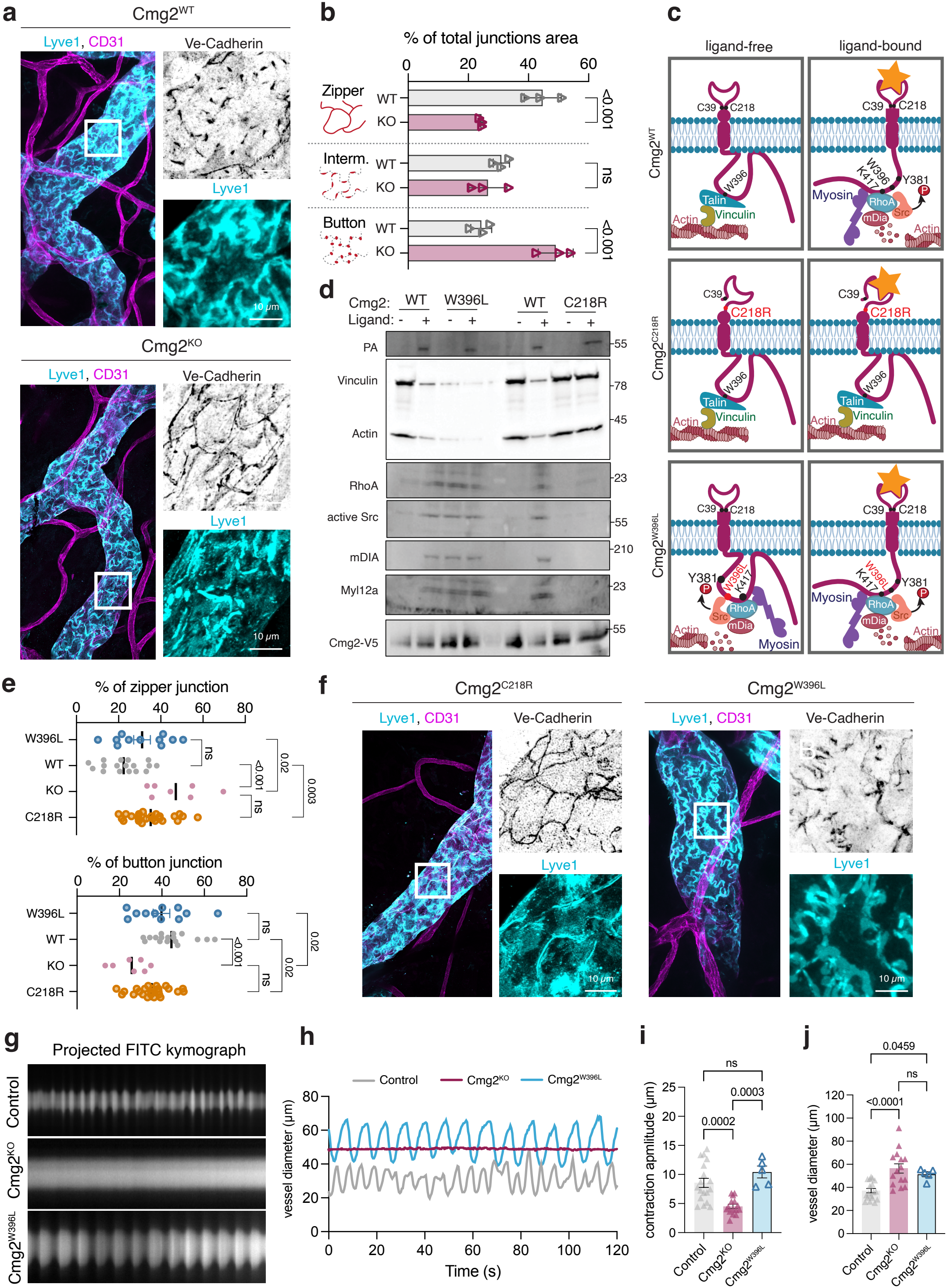
CMG2 conformational switching regulates lymphatic capillary endothelial junctional organization. **(a)** Representative whole-mount immunofluorescence images of dermal lymphatic capillaries in the ears of *Cmg2* WT and *Cmg2* KO mice. Tissues were stained for LYVE1 (cyan), CD31 (magenta) and VE-cadherin (grayscale) to visualize lymphatic endothelial junctions. Magnified images illustrate the characteristic discontinuous button junctions in WT lymphatic capillaries and the predominantly continuous zipper-like junctions in *Cmg2* KO mice. Scale bars, 10 µm. **(b)** Quantification of the proportion of VE-cadherin-positive junctional area classified as zipper, intermediate or button junctions in *Cmg2* WT and *Cmg2* KO lymphatic capillaries, using the automated image-analysis pipeline described in Materials and Methods. Three mice per genotype. **(c)** Schematic representation of the ligand-dependent conformational switching of WT CMG2 and the effects of the HFS-associated C218R and W396L variants on its interaction with intracellular cytoskeletal machinery. Ligand binding to WT CMG2 promotes a transition from the Talin–Vinculin–Actin (TVA)-associated state to a RhoA-associated state involving downstream cytoskeletal effectors. The C218R variant remains associated with the TVA machinery following ligand binding, whereas the W396L variant constitutively favors association with RhoA and its downstream effectors. **(d)** Western blot analysis of proteins co-immunoprecipitated with V5-tagged WT CMG2 or the disease-associated C218R and W396L variants, in the absence or presence of protective antigen (PA), a CMG2-binding ligand. Immunoblotting was performed for the indicated components of the TVA complex and RhoA-associated cytoskeletal machinery, including talin, vinculin, actin, RhoA, mDia, myosin light chain MYL12A and active Src. **(e)** Quantification of the proportion of VE-cadherin-positive zipper (upper panel) and button (lower panel) junctions in lymphatic capillaries from *Cmg2* WT, *Cmg2* KO, *Cmg2* C218R and *Cmg2* W396L mice. Junction morphology was quantified using the automated pipeline described in Materials and Methods. At least seven vessels from three mice per genotype. **(f)** Representative whole-mount immunofluorescence images of dermal lymphatic capillaries from *Cmg2* C218R and *Cmg2* W396L knock-in mice, stained for LYVE1 (cyan), CD31 (magenta) and VE-cadherin (grayscale). Magnified images illustrate the predominance of continuous zipper-like junctions in *Cmg2* C218R mice and the preservation of discontinuous button junctions in *Cmg2* W396L mice. Scale bars, 10 µm. **(g)** Representative FITC fluorescence kymographs of popliteal collecting lymphatic vessels from control *Cmg2* KO mice and *Cmg2* W396L mice illustrating rhythmic vessel contractions in controls and Cmg2 W396L and strongly attenuated contractions in CMG2-deficient mice. **(h)** Representative time courses of popliteal collecting lymphatic vessel diameter (µm) in control, *Cmg2* KO and *Cmg2* W396L mice. **(i–j)** Quantification of (i) contraction amplitude (µm) and (j) vessel diameter in control *Cmg2* KO mice and *Cmg2* W396L mice. For each genotype, at least 5 mice were analyzed, with at least three measurements per mouse. Triangle represent mice mean. The control group and the *Cmg2* KO data are also represented in Fig3 d,e.

We previously demonstrated that CMG2 can associate in a conformation-dependent manner with two distinct intracellular actin cytoskeleton-related molecular complexes: the Talin–Vinculin–Actin (TVA) machinery and a complex involving the small GTPase RhoA and its downstream cytoskeletal effectors, such formin mDia and the myosin light chain MYL12A^30^. In a resting state, CMG2 interacts with TVA, and upon extracellular ligand binding, it releases TVA and recruits active RhoA, which in turn recruits its effectors (Fig. 4c, upper panels)^30^. Ligand recognition is thus coupled to intracellular reorganization of the actin cytoskeleton. We investigated whether this property of CMG2 contributes to the regulation of lymphatic endothelial junctions.

We made use of two HFS-causative CMG2 variants, C218R and W396L, which differentially affect the ligand-dependent TVA-to-RhoA switch (Fig. 4c, middle and lower panels, respectively). Cys218 is located extracellulary at the C-terminal end of the von Willebrand factor A (vWA) domain of CMG2 and forms a disulfide bond with Cys39^50^. The C218R substitution did not prevent CMG2 expression or ligand binding, as assessed using protective antigen (PA), the CMG2-binding subunit of anthrax toxin (Fig. 4d). However, even in the ligand-bound state, CMG2 C218R failed to undergo the transition to the RhoA-recruiting state, remaining persistently associated with talin, vinculin, and actin. (Fig. 4c,d). Thus, C218R mutation uncouples extracellular ligand recognition from the intracellular conformational switch. The second mutation, W396L, is located within the conserved cytoplasmic domain of CMG2 and contributes to the interaction with talin^30^. We reported previously that the W396L substitution disrupts talin binding and promotes constitutive association with RhoA and its downstream effectors, irrespective of ligand binding, and promotes actin dynamics^30^.

The two HFS variants thus stabilize the distinct CMG2 states: C218R favors the TVA-associated state, whereas W396L favors the RhoA-recruiting state (Fig. 4c,d). We therefore generated two knock-in mouse lines carrying either the C218R or W396L substitution. As expected for pathogenic HFS mutations, both variants resulted in progressive collagen VI accumulation in the uterus and skeletal muscle of mice (Extended Fig. 6a-d). Of note, the C218R mutation leads to the most severe form of the syndrome^18^ while W396L causes a milder form^30^.

We next examined lymphatic capillary junctional organization in the ears of these knock-in mice. Strikingly, Cmg2 C218R mice exhibited a pronounced shift towards continuous VE-cadherin junctions, closely resembling the phenotype of Cmg2 KO mice (Fig. 4e,f). In contrast, Cmg2 W396L mice retained the characteristic discontinuous button-junction pattern and were indistinguishable from control littermates (Fig. 4e,f). These genotype-dependent differences were specific to the lymphatic capillaries, as blood endothelial cells and collecting lymphatic endothelial cells retained their characteristic continuous zipper-like junctions irrespective of the Cmg2 genotype (Extended Fig. 6e).

The presence of button junctions in the capillary of Cmg2 W396L mice would predict that the lymphatic capillaries in these mice retain the ability to drain interstitial fluid. To test this, we performed microlymphangiography of the popliteal collecting lymphatic vessels in these mice (Fig. 4g-j). Consistent with the presence of button junctions in the capillary, the popliteal collecting vessel contraction of Cmg2 W396L mice was normal (Fig. 4g-i). Some enlargement of the vessels was still detectable (Fig. 4g,j), suggesting that the lymphatic system of the Cmg2 W396L mice might not be fully identical to that of control mice.

Together, these genetic and functional analyses link the molecular ability of CMG2 to recruit RhoA in response to ligand-binding to the specialized lymphatic capillary junctional organization in vivo. These findings support a model in which CMG2 translates extracellular ligand engagement into a change of cytoskeletal dynamics that drive the specialized button-junction architecture of lymphatic capillaries.

## DISCUSSION

Lymphatic capillaries face a distinctive cellular challenge: their endothelial cells must form vessels that are sufficiently permeable to take up interstitial fluid while maintaining the structural organization required for directional transport^1,3,7^. Achieving this balance requires endothelial cells to adapt their signaling, cytoskeleton and junctional architecture to their extracellular environment. Here, we identify CMG2 as an extracellular receptor that contributes to this coordination. Loss of CMG2 causes developmental abnormalities of the lymphatic vasculature, among which altered lacteal morphology in the intestine and lack of the specialized discontinuous junction organization of dermal lymphatic capillaries, which are associated with defective fluid uptake and transport, and severely impaired collecting-vessel contraction and ejection capacity (Fig. 5).

**Figure 5.**
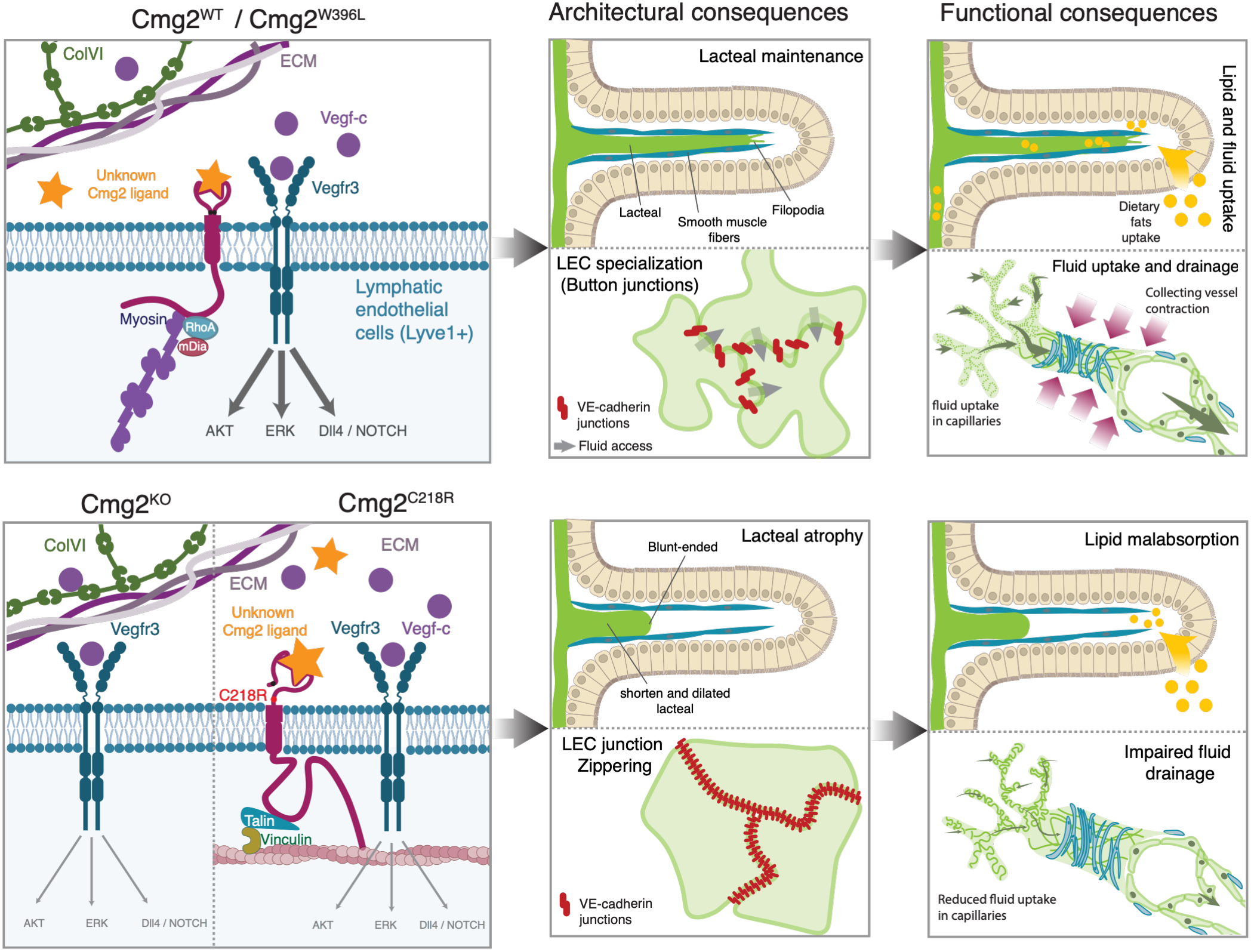
Proposed model of CMG2 function in lymphatic endothelial signaling, vascular architecture and junctional specialization. The presence of RhoA-bound state of Cmg2 (either after ligand-induced switching of CMG2^WT^ from a Talin–Vinculin–Actin-bound or with the constitutively active state of Cmg2^W396L^) sustains VEGFC–VEGFR3 signaling output, tip cell filopodia and discontinuous button junctions, supporting fluid and lipid uptake and downstream drainage (top panel). Absence of CMG2 (Cmg2^KO^) or loss of switching despite retained ligand binding (Cmg2^C218R^) results in blunt-ended, dilated lacteals, conversion of buttons to zipper junctions and impaired drainage (bottom).

Within the lymphatic vasculature, *Cmg2* expression is high in LYVE1⁺ capillary LECs and very low in collecting and valve LEC populations. Deletion of *Cmg2* in LYVE1-lineage cells reproduced the impaired lymph drainage, collecting vessel dilatation and loss of contractility observed in full-body knockout animals. Together with the cellular consequences of acute CMG2 depletion in primary human LECs, these findings provide evidence for a cell-intrinsic role of CMG2 in lymphatic endothelial cell function. Because constitutive *Lyve1*-Cre also targets LYVE1-expressing macrophages, we cannot exclude their contribution to the in vivo phenotype. Nevertheless, the strong enrichment of *Cmg2* in capillary LECs, together with the defective fluid uptake and collecting-vessel contractility observed following deletion of *Cmg2* in the LYVE1 lineage, support a model in which loss of CMG2 in lymphatic capillaries leads to impaired pumping of downstream collecting vessels.

This work identified two cellular mechanisms through which CMG2 controls capillary LEC behavior. The first is the VEGFC responsiveness of LECs (Fig. 5). Acute CMG2 depletion in primary human LECs strongly reduced VEGFC-induced AKT and ERK activation. VEGFC-VEGFR3 signaling is a major regulator of lymphatic endothelial growth and sprouting, and it contributes to lacteal maintenance and tip-cell behavior^8,9,12^. Consistently, loss of CMG2, which did not alter the overall abundance of VEGFC or VEGFR3 led to short, blunt-ended lacteals lacking the tip-cell filopodia normally observed for actively extending lacteals. Our observations therefore identify CMG2 as a regulator of VEGFC responsiveness in vitro and in vivo. Where CMG2 acts within this pathway remains to be determined and could involve VEGFR3 activation, receptor organization, trafficking or coupling to downstream signaling components.

The second mechanism identified here implies that CMG2-dependent cellular process involves endothelial junctional organization. Lymphatic capillaries are characterized by discontinuous button-like junctions that permit fluid entry while maintaining endothelial cohesion^3,7^. In *Cmg2* KO dermal lymphatic capillaries, the overall vascular network remained intact. However the capillary LECs failed to undergo the final junction remodeling step into button formation. HFS-associated mutations provided an opportunity to test whether this phenotype depends simply on the presence and ligand-binding capacity of CMG2 or on its ability to transmit extracellular ligand engagement into a distinct intracellular state. CMG2 C218R retains ligand-binding capacity but fails to undergo the ligand-induced switch from a Talin-Vinculin-Actin-associated state to a RhoA-recruiting state. Mice carrying this mutation phenocopied the *Cmg2* KO mice, showing zipper junctions. Conversely, W396L, which disrupts talin association and constitutively adopts the RhoA-recruiting state, allowed the formation of button-like junctions (Fig. 4), which is known to depend on actin organization and VE-cadherin coupling^7,51^. These disease-associated variants therefore function as separation-of-state alleles. Thus, extracellular ligand binding is not by itself sufficient: CMG2 must both recognize the extracellular environment through ligand engagement and translate this information into a change in its intracellular cytoskeletal-association state to determine lymphatic capillary junctional organization. While VEGFR3 signaling has been implicated in button-junction organization^11^, whether the effects of CMG2 on VEGFC responsiveness and on the TVA-to-RhoA switch represent connected or parallel outputs will require future investigation.

Unexpectedly, the lymphatic function of CMG2 is separable from its established role in collagen VI homeostasis. CMG2 mediates collagen VI uptake and degradation, and loss of this function contributes to the extensive extracellular matrix accumulation characteristic of HFS^27,30^. However, collagen VI did not detectably accumulate around affected popliteal collecting vessels, consistent with its lack of expression in LECs (Fig. 1f), and its genetic ablation failed to rescue vessel dilatation or impaired contraction. Moreover, both C218R and W396L caused collagen VI accumulation in muscles and the uterus, whereas they had opposite effects on junction organization in lymphatic capillaries. The HFS alleles thus provide a second separation of function: the CMG2 conformational state sufficient to support discontinuous junction organization is not sufficient to support collagen VI turnover. These observations genetically separate two physiological functions of CMG2: ECM homeostasis and control of lymphatic endothelial junctional state. They also indicate that the extracellular ligand triggering CMG2 switching in lymphatic capillaries is distinct from collagen VI, although its identity remains to be discovered. While LECs express collagen IV or laminin, these ECM proteins are unlikely to be the CMG2 ligands, given their inability to trigger the TVA-to-RhoA switch in CMG2^30^.

The here identified functional separation broadens the cell-biological framework through which the function of CMG2 should be considered and provides the first mutation-specific genotype-phenotype correlation for HFS. HFS has largely been viewed as a connective tissue disorder caused by defective ECM homeostasis induced by impaired CMG2-mediated collagen turnover^19,23,27^. Our findings show that CMG2 also controls lymphatic endothelial organization and that this capacity is not lost for all HFS-inducing mutations. HFS is indeed a syndrome with a wide range of symptoms and severity. Loss of the ability of CMG2 to regulate the actin cytoskeleton spatially in response to extracellular ligand binding appears particularly relevant to HFS manifestations such as lethal recurrent diarrhea and protein-losing enteropathy, where altered lymphatic function could contribute alongside the collagen VI turnover deficiency. Precise genotype-phenotype correlation should allow stratification of HFS-patient and the design of symptom-specific therapeutic interventions.

Together, our findings extend the physiological functions of CMG2 beyond extracellular matrix homeostasis and identify it as a key regulator of lymphatic capillary function. More broadly, they show how a receptor that reads the extracellular environment can translate this information into the cytoskeletal states that define specialized endothelial architecture in vivo. The identity of the ligand sensed by CMG2 in lymphatic capillaries, how CMG2 promotes VEGFC responsiveness, and how this signaling relates to the TVA-to-RhoA switch remain important questions for future work. Beyond lymphatics, these results position matrix-sensing receptors as candidate regulators of how tissues adapt their architecture to mechanical stress.

## METHODS

### Mouse models

All animal experiments were performed in accordance with Swiss federal legislation and approved by the Veterinary Authorities of the Canton of Vaud (License VD 3497, EPFL) and in accordance with the ARRIVE guidelines and the 3R principles. Mice were maintained under specific pathogen-free (SPF) conditions on a 12 h light/dark cycle with ad libitum access to food and water. All experiments used age- and sex-matched littermate controls.

The *Cmg2* KO (Cmg2^KO^) mouse line was generated by targeted deletion of exon 3 of the *Antxr2* gene as previously described^27,32,37^. Mice were backcrossed for at least 10 generations onto the C57BL/6J background (Charles River Laboratories). Heterozygous breeders were intercrossed to generate homozygous knockout mice and wild-type littermate controls.

The *Col6a1* KO (Col6a1^KO^) mouse line was obtained from Bonaldo et al.^52^ and maintained on a C57BL/6J background. *Cmg2*KO;*Col6a1*KO double knockout mice were generated by intercrossing the respective single knockout lines.

For conditional deletion of *Cmg2* in LYVE1⁺ lymphatic endothelial cells, *Cmg2*fl/fl mice were crossed with *Lyve1*-Cre mice (Jackson Laboratory, stock #012601) to generate *Lyve1*Cre;*Cmg2*fl/fl mice (hereafter Lyve1^ΔCmg^^2^). *Lyve1*Cre;*Cmg2*+/+ littermates were used as controls.

For in vivo visualization of lymphatic valves during microlymphangiography, *Cmg2* KO mice were crossed with Prox1-mOrange2 reporter mice^53^ to generate *Cmg2* KO;Prox1-mOrange2 and *Cmg2* WT;Prox1-mOrange2 mice.

Two point-mutant knock-in mouse lines were generated by CRISPR/Cas9-mediated homology-directed repair in B6D2F1 embryos at the E0.5 stage. For the Cmg2 C218R line, a ribonucleoprotein (RNP) complex comprising Cas9 protein and a guide RNA (gRNA sequence: 5’-CACTTGAAGGACTCAATTCC-3’) was co-electroporated with a single-stranded oligonucleotide (ssOligo) donor template (5’-ccatgggactcacatgctacaattagtcttatagcttattattttttttatccttttcagatattagctcaatca*CGC*actgaaatA*c*tggaattgagtccttcaagtgtctgtgtagggggtaagtg-3’; introduced mutations in uppercase) to introduce the p.C218R substitution. For the Cmg2 W396L line, a RNP complex with gRNA (5’-CCTTCATTTTAAAGGTCCGC-3’) was co-electroporated with the ssOligo donor (5’-gcaccttcctctgtagatcctttatctcc*tag*gcggacctttaaaatgaaggagacattgctgtcaatcaaatcatcccagagtaccaagctcttatgctgcccacagtcctttgattcaccagtccg-3’) to introduce the p.W396L substitution. Founder mice were identified by Sanger sequencing of the targeted locus and backcrossed onto the C57BL/6J background. Both lines were maintained as heterozygous breeders and homozygous knock-in mice were generated by intercrossing.

Genotyping was performed by Transnetyx (Cordova, TN, USA) using real-time PCR on ear biopsies with probe-based assays specific for each allele.

### Tissue preparation and histology

Tissues collected after euthanasia were fixed in 4% paraformaldehyde overnight at 4°C and embedded in paraffin or directly frozen in OCT embeeding matrix ( Cryomatrix, thermos ref:6769006) and sectioned at 4 µm thickness. Sections were deparaffinized with xylene and rehydrated through a graded ethanol series to distilled water. For routine morphological assessment, sections were stained with haematoxylin and eosin (H&E) using standard protocols. Frozen muscle cross-sections (10 µm) were fixed and permeabilized in ice-cold methanol:acetone (1:1) for 10 min at -20 °C. After two PBS washes with gentle agitation, sections were blocked for 60 min at room temperature in PBS with 10% goat serum (GS). Primary antibodies, diluted in PBS with 5% GS, were then applied overnight at 4 °C.

For immunofluorescence on paraffin sections, de-waxed sections were subjected to antigen retrieval by boiling in citrate buffer (10 mM, pH 6.0) for 20 min. Non-specific antigenic sites were blocked with 1% BSA in PBS, and sections were incubated with primary antibodies in a humidity chamber overnight at 4°C. After washing, sections were incubated with fluorescent secondary antibodies for 1 h at room temperature, counterstained with Hoechst (1:5,000), and mounted with Fluoromount-G. Primary antibodies used for tissue sections included: rabbit anti-LYVE-1 (Abcam, AB14917; 1:200), rabbit anti-Collagen VI (Abcam, cat. Ab6588;; 1:1,000), and mouse anti-α-smooth muscle actin (αSMA; Invitrogen, cat. 14-9760-82; 1:200). Secondary antibodies were used at 1:1,000 dilution.

### Whole-mount immunostaining of intestinal villi

The duodenum was dissected and flushed thoroughly from both ends using a 50 ml syringe to remove luminal contents. The tissue was opened longitudinally with artery scissors and pinned flat in cold PBS. Samples were fixed in 4% PFA overnight at 4°C, then washed three times for 10 min each on a shaker at 4°C. Sequential incubation in PBS + 10% sucrose (3 h, 4°C) and PBS + 20% sucrose + 10% glycerol (overnight, 4°C) were performed and tissue. Samples were then rinsed once in ice-cold PBS and stored in PBS + 0.01% sodium azide at 4°C until staining.

For immunostaining, 0.5–1 cm pieces of duodenum were re-pinned in 6- or 12-well plates and incubated in blocking buffer (PBS + 5% FBS + 0.3% Triton X-100 + 0.5% BSA + 0.1% sodium azide) for 1–2 h at 4°C. Primary antibodies were diluted in blocking buffer and incubated overnight at 4°C. Samples were washed four times for 30–60 min each in PBS + 0.3% Triton X-100. Secondary antibody solutions were centrifuged at 5,000 rpm for 10 min prior to use, then applied overnight at 4°C. Samples were washed ten times for 30 min each in PBS + 0.3% Triton X-100. Single-layer villi were dissected and mounted in Fluoromount-G.

### Whole-mount immunostaining of mesenteric lymphatic vessels

Mesenteric lymphatic vessels from newborn (P0) were dissected and pinned flat in an elastomer-coated Petri dish. Samples were rinsed several times in ice-cold PBS and fixed in 4% PFA in PBS for 1–4 h at 4°C. After three washes of 15 min each in ice-cold PBS, samples were stored in PBS + 0.1% sodium azide at 4°C until staining.

For immunostaining, samples were incubated in blocking buffer (PBS + 0.5% BSA + 5% normal donkey serum + 0.3% Triton X-100 + 0.1% sodium azide) for at least 6 h at 4°C. Primary antibodies were diluted in blocking buffer and incubated overnight at 4°C. Samples were washed five times for 1 h each in washing buffer (PBS + 0.3% Triton X-100) at 4°C. Secondary antibodies (Alexa Fluor-conjugated, 2 mg/ml stock; 1:500 in blocking buffer) were applied overnight at 4°C. Samples were washed extensively — at least ten times for 30 min each in washing buffer at 4°C and stained samples were re-fixed by immersion in 4% PFA in PBS for 2–3 days at 4°C, followed by five washes of 15 min each in ice-cold PBS at 4°C. For mounting, samples were rinsed in PBS to remove azide, transferred onto glass slides, and excess PBS was carefully removed before mounting in ProLong Gold Antifade Mounting Medium (Thermo Fisher Scientific, P36930).

### Whole-mount immunostaining of ear skin

Mouse ears were dissected at the base and placed in PBS. The posterior and anterior skin layers were separated. Both layers were fixed in 4% PFA for 2 h at room temperature, then washed three times for 10 min each in PBS at room temperature. The base region was trimmed, hairs and excess adipose and connective tissue were removed, and the cartilage was peeled from the anterior skin using fine curved forceps. Samples were stored in PBS at 4°C until staining.

Skin pieces were blocked in blocking buffer (PBS + 1% FBS + 2% BSA + 0.3% Triton X-100) for 2 h at room temperature with agitation. Primary antibodies were diluted in blocking buffer and applied overnight at 4°C. Samples were then washed three times for 15 min each in PBS + 0.3% Triton X-100. Secondary antibody solutions were centrifuged prior to use, then applied overnight at 4°C (or 2 h at room temperature). After three washes of 15 min each in PBS + 0.3% Triton X-100, skin pieces were mounted hair-side down in Fluoromount-G.

### Antibodies

The following primary antibodies were used for immunostaining or in vitro immunofluorescence: rat anti-mouse CD31 (BD Biosciences, cat. 557355; 1:100), rabbit anti-mouse LYVE-1 (Abcam, cat. AB14917; 1:200), goat anti-mouse VE-cadherin (R&D Systems, cat. AF1002; 1:100), goat anti-PROX1 R&D Systems, cat. AF2727; 1:150), rabbit anti-Collagen VI (Abcam, cat. Ab6588; 1:1000), and mouse anti-α-smooth muscle actin (αSMA; Invitrogen, cat. 14-9760-82; 1:100), were used. For western blotting, the following antibodies were used: rabbit anti-Collagen VI (Abcam, cat. Ab6588; 1:1,000), rat anti-mouse ANTXR2/CMG2 (Clone 8F7, 1:2), rat anti-human ANTXR2/CMG2 (Clone 2F6, 1:2), mouse anti-GAPDH (Invitrogen, cat. 398600; 1:2000), anti-V5, anti-Actin (Millipore; 1;3000), anti PA (1;1000), anti-vinculin (Sigma; 1;2000), anti RhoA (Cell signaling; 1;2000), anti-activeSrc (MBL.international AT-7016; 1;1000), anti mDIA (Thermo-Fisher; 1;1000), anti-Myl12a (Santa cruz; 1/1000), rabbit anti-phospho-AKT (Ser473; Cell Signaling Technology; 1:1,000), rabbit anti-total AKT (Cell Signaling Technology; 1:1,000), rabbit anti-phospho-ERK1/2 (Thr202/Tyr204; Cell Signaling Technology; 1:1,000), rabbit anti-total ERK1/2 (Cell Signaling Technology; 1:1,000), Goat anti-VEGFR3 R&D Systems, cat. AF743 ; 1:250), and mouse anti-VEGFC (Santa cruz; sc374628, 1:100), anti Col6a3 (1:100) and anti-col6a6 (1:200).

Secondary antibodies for immunofluorescence were all from Thermo Fisher Scientific and used at 1:500: donkey anti-rat Alexa Fluor 488, donkey anti-rabbit Alexa Fluor 647, and donkey anti-goat Alexa Fluor 568. HRP-conjugated secondary antibodies were used for western blotting at 1:5,000.

### Image acquisition and analysis

Fluorescence images of whole-mount preparations and paraffin sections were acquired on an Olympus VS200 whole slide scanner (OlyVIA software) using ×20 or ×40 air objectives. Immunofluorescence images of ear skin whole-mounts were acquired on a Nikon-Crest spinning-disk confocal microscope. All image analysis was performed in Qupath or Fiji/imageJ.

Lacteal length and diameter were manually measured on LYVE-1 and DAPI-stained whole-mount duodenum. Vessel branching in the mesentery was quantified as the number of branch points per mm² of tissue area. Lymphatic valve maturity was scored as ring-shaped (immature) or V-shaped (mature) based on PROX1 staining morphology. Lymphatic vessel area in lung sections was quantified as the mean area of LYVE-1⁺ vessels. Tip cell morphology in intestinal lacteals was scored as blind-ended (no filopodia) or filopodia-bearing on LYVE-1-stained whole-mount duodenum images.

### Quantification of junction morphology

Automated quantification of VE-cadherin junction morphology was performed in QuPath (v0.5) using a two-stage pipeline (Extended Fig 7a). In the first stage, ROI were manually drawn in area positive for Lyve1+ but excluding Cd31^High^ area corresponding to overlapping blood vessels. Then, a pixel classifier (Random Forest, 50 trees, max depth 25) was applied to the VE-cadherin channel at a pixel resolution of 0.114 µm/pixel to segment VE-cadherin-positive signal from background. The classifier used multiscale Gaussian filter features computed at three spatial scales (σ = 2, 4, and 8 pixels), with four feature types per scale: Gaussian smoothing, Laplacian of Gaussian, gradient magnitude, and Hessian determinant (12 features total). In the second stage, individual VE-cadherin junction objects detected within the lymphatic vessel ROI were classified into three morphological categories — button (discontinuous), zipper (continuous), or intermediate — using a Random Forest object classifier (50 trees, max depth 25) trained on five shape measurements per object: area (µm²), circularity, ellipse-fit major axis (µm), Feret diameter (µm), and maximum diameter (µm). Training annotation was assigned to the three categories accordingly to their length: Button <4.72µm, Intermediate between 4.72 and 7.85µm, and zipper >7.85µm. The proportion of each junction type was calculated as the area of objects assigned to each class divided by the total area of classified junction objects per image.

### Microlymphangiography

Popliteal collecting lymphatic vessel contractility was assessed by intravital microlymphangiography as described by Liao et al.^45^ with minor adaptations. Mice were anesthetized by intraperitoneal injection of ketamine/xylazine (100/10 mg/kg). FITC-dextran (2,000 kDa; Sigma Aldrich cat # FD2000S; 2% w/v in PBS) was injected intradermally into the footpad (2–3 µl). A small surgical incision was made along the medial aspect of the hindlimb from the ankle toward the popliteal region to expose the afferent popliteal collecting lymphatic vessels. Excess fat and connective tissue were carefully removed by blunt dissection to optimize optical access without damaging the vessels.

The mouse was positioned in a petri dish with the exposed vessels flat against the dish bottom and placed on a heated stage to maintain body temperature. After a 10–15 min equilibration period, time-lapse fluorescence images were acquired on a CellExcellence microscope (Olympus) at a maximum inter-frame interval of 200 ms. Mechanical stimulation of the footpad was applied to induce uptake. Vessel diameter was measured over time from the acquired image sequences. At least three time-lapse acquisitions per mouse were recorded.

Quantification of vessel contractility was performed using a custom Fiji/Groovy script. Briefly, vessel diameter over time was extracted from segmented vessel traces. For each vessel segment and time series, local maxima and minima in the diameter–time curve were identified using a peak-and-valley algorithm. For each maximum, the next subsequent minimum was identified, and contraction amplitude (ΔThickness = diameter at maximum − diameter at minimum) and the time interval between maximum and minimum (ΔTime) were computed. Ejection fraction was calculated as the fractional volume change per contraction cycle assuming a cylindrical vessel geometry, as described in Liao et al.^45^. Valve closure frequency was quantified from Prox1-mOrange fluorescence time-lapse sequences in Cmg2KO;Prox1-mOrange mice. Sex effect was analyzed on primary outcome of microlymphangiography and no differences were observed between female and male in Cmg2WT (Extended Fig 7b) mice Cmg2KO mice (Extended Fig 7c).

### Primary lymphatic endothelial cell culture

Primary human neonatal dermal lymphatic microvascular endothelial cells (HMVEC-dLyNeo; Lonza, cat. CC-2812) were maintained in Microvascular Endothelial Growth Medium-2 (EGM-2MV BulletKit, Lonza, cat. CC-3202) supplemented with the EGM-2MV SingleQuots Kit (Lonza, cat. CC-4147) at 37°C in a humidified 5% CO₂ atmosphere. Cells were used between passages 5 and 8. For all experiments, LECs were seeded at a density of 30,000 cells/cm² (2.85 × 10⁵ cells per well in 6-well plates; 5.7 × 10⁴ cells per well in 24-well plates) and allowed to attach overnight before transfection.

### siRNA transfection

CMG2 silencing was achieved by transfection with siRNA using Lipofectamine RNAiMax (Thermo Fisher Scientific) according to manufacture instructions. Briefly, siRNA (final concentration 30 nM) was diluted in OptiMEM. Lipofectamine RNAiMax was separately diluted in OptiMEM. SiRNA solution was added to the diluted Lipofectamine, mixed gently, and incubated for 5 min at room temperature. The complex was added to cells in complete medium in 24-well plates and cells were incubated for 72 h before downstream assays. A non-targeting siRNA was used as a negative control in all experiments.

### VEGF-C stimulation and cell lysis

Seventy-two hours after transfection, LECs were serum-starved overnight in basal endothelial cell medium without supplements. Cells were then stimulated with recombinant human VEGF-C (100 ng/ml; diluted 1:2,500 from a 250 µg/ml stock) in serum-free medium for 5,10,20,30 or 60 min at 37°C. Stimulation was terminated by removing the medium, washing once with ice-cold PBS, and lysing cells in NP-40 lysis buffer (50 mM Tris-HCl pH 7.4, 150 mM NaCl, 1% NP-40) supplemented with protease inhibitor cocktail and phosphatase inhibitors. Lysates were incubated on ice with agitation for 15 min and clarified by centrifugation.

### Western blotting

For cell lysates, lysate was mixed with 6× Laemmli sample buffer and denatured at 95°C for 5 min. For tissue lysates, duodenum or lung fragments were homogenized in IP buffer (0.5% NP-40, 500 mM Tris-HCl pH 7.4, 20 mM EDTA, 2 mM benzamidine, 10 mM NaF, protease inhibitor cocktail) using a Lysing Matrix tube (MP Biomedicals) in a tissue lyser (Qiagen; 2 × 2 min at 20 Hz), then pelleted at 5,000 rpm for 3 min at 4°C. Protein concentration was determined by BCA assay (Pierce/Thermo Fisher Scientific) and samples were normalized prior to loading.

Proteins were resolved on 4–20% gradient SDS-PAGE gels (Bio-Rad) at 115–120 V for 1 h 45 min and transferred to PVDF membranes using a semi-dry transfer system (Bio-Rad Trans-Blot Turbo; 15 V, 15 min). Membranes were blocked in PBS + 5% skimmed milk + 0.5% Tween-20 for 15 min at room temperature, then incubated with primary antibodies overnight at 4°C. After three washes in PBS-T, membranes were incubated with HRP-conjugated secondary antibodies for 1 h at room temperature and signal was detected by enhanced chemiluminescence (ECL). Band intensities were quantified using Fiji/ImageJ and normalized to the corresponding total protein or loading control as indicated.

### CMG2 conformational state and protein interaction assays

CMG2 conformational switching was assessed using the anthrax toxin protective antigen (PA) as a ligand, as previously described^30^. Mouse CMG2 (isoform 4, UniProt P58335-4) was cloned into a pcDNA3.5/V5-HIS-TOPO expression vector. Point mutations (C218R, W396L) were introduced by site-directed mutagenesis. Plasmids were transfected into RPE-1 cells (ATCC CRL-4000; grown in DMEM + 10% FBS + penicillin/streptomycin) for 48 h using Mirus TransIT according to the manufacturer’s protocol. Cells expressing wild-type or mutant CMG2 were incubated with PA (1 µg/ml) for 30 min at 37°C to induce the ligand-bound conformation. Cells were then lysed in NP-40 buffer and subjected to co-immunoprecipitation or pull-down assays to assess the association of CMG2 with Talin, Vinculin, RhoA, the formin mDia, and myosin light chain MYL12A. For immunoprecipitation, samples were pre-cleared with Protein G Sepharose beads and incubated with the indicated antibody overnight at 4°C, followed by incubation with Protein G Sepharose beads for 1 h. Immunoprecipitated proteins were analyzed by western blotting. Protein expression levels of CMG2 mutants were verified by western blot to confirm that differences in binding were not due to altered expression.

### Quantitative RT-PCR

Mouse tissues were disrupted using a Lysing Matrix tube (MP Biomedicals) and homogenized in a tissue lyser (Qiagen; 2 × 2 min) followed by RNA extraction using the RNeasy Mini Kit (Qiagen) according to the manufacturer’s instructions. RNA concentration was measured by NanoDrop spectrophotometry. One microgram of total RNA was used for reverse transcription. Quantitative real-time PCR was performed in triplicate using SYBR Green MasterMix (Life Technologies) on a QuantStudio 6 Real-Time PCR System (Applied Biosystems). mRNA levels were normalized to the geometric mean of two reference genes, ribosomal protein S9 (*Rps9*) and eukaryotic translation elongation factor 1 alpha 1 (*Eef1a1*), and results were expressed as 2^(−ΔΔCt) × 100%. Primer sequences are listed below in 5’ – 3’ : VEGFR3 Forward : GGCAAATGGTTACTCCATGACC ; reverse : ACAACCCGTGTGTCTTCACTG. VEGC Forward : GTGAGGTGTGTATAGATGTGGGG ; reverse : ACGTCTTGCTGAGGTAACCTG.

### LEC proliferation assay

LEC proliferation was assessed 72 h after siRNA transfection by Ki67 immunostaining. Cells were fixed in 4% PFA for 15 min at room temperature, permeabilized with PBS + 0.1% Triton X-100 for 5 min, blocked in PBS + 5% normal donkey serum for 30 min, and incubated with rabbit anti-Ki67 antibody (Abcam, ab16667; 1:1,000) overnight at 4°C. After three washes in PBS, cells were incubated with anti-rabbit Alexa Fluor 488 secondary antibody (1:500) for 1 h at room temperature and nuclei were counterstained with Hoechst 33342 (1 µg/ml). The percentage of Ki67⁺ cells was quantified from fluorescence images using Fiji/ImageJ. At least 12 replicates from three independent experiments were analyzed per condition.

### Wound healing assay

LEC migration was assessed using a wound healing assay with IBIDI culture inserts (IBIDI, cat. 80209). LECs were seeded at 30,000 cells/cm² (5.7 × 10⁴ cells per well in 24-well plates) and transfected with siRNA as described above. After 72 h, IBIDI inserts were removed to create a defined cell-free gap. Cells were washed once with PBS and incubated in complete medium. Phase-contrast images of the wound area were acquired at 0 h and at regular intervals over 48 h. Wound area was quantified at each time point using Fiji/ImageJ and expressed as the percentage of the initial wound area remaining. Nine replicates from three independent experiments were analyzed per condition.

### Single-cell RNA-seq data analysis

Publicly available single-cell RNA-seq data from adult mouse mesenteric tissue (Gene Expression Omnibus accession GSE156320; SuperSeries subset GSE156319) were obtained from the Single Cell Portal, using the log-normalized expression matrix, per-cell metadata, and pre-computed UMAP coordinates released alongside the original publication33. Cells profiled by 10x Genomics Chromium 3′ chemistry were previously subjected to quality filtering, SCTransform normalization, principal component analysis, UMAP embedding, unsupervised clustering, and cell-type annotation by the original authors; these processing steps were not repeated in the present study. To characterize Cmg2 expression in a wild-type reference context, only cells from the wild-type (Foxc2flox/flox) samples were retained (n = 9,312 cells) yielding 17 cell populations spanning lymphatic endothelial subtypes, blood endothelial subtypes, and stromal populations. Cmg2 expression was visualized on the pre-computed UMAP embedding as a feature plot and quantified across all 17 clusters as a dot plot in which dot size encodes the fraction of cells with detectable expression and color encodes z-scaled mean log-normalized expression across clusters. All analysis and visualization were performed in Python 3.11 with pandas and matplotlib

### Statistical analysis

Statistical analyses were performed using GraphPad Prism. Data are presented as mean ± SEM or as individual data points with the mean, as indicated in figure legends. Each data point corresponds to a single measurement; each triangle corresponds to the mean per mouse. Sample sizes (number of mice and measurements per mouse) are indicated in each figure legend.

Comparisons between two groups were performed using unpaired two-tailed Student’s t-test or Mann-Whitney U test depending on data distribution, assessed by Shapiro-Wilk normality test. Comparisons among more than two groups were performed by one-way ANOVA followed by Tukey’s or Sidak’s post-hoc test, or by Kruskal-Wallis test with Dunn’s correction for non-parametric data. Categorical data (e.g. valve maturity scores, junction type classification, tip cell morphology) were compared using Fisher’s exact test or chi-squared test. A p-value < 0.05 was considered statistically significant. Sample sizes were determined based on prior experiments and power calculations. Investigators were blinded to genotype during data collection and analysis. All available samples meeting predefined quality criteria were included; exclusions were limited to technical artifacts.

## Supporting information

Compressed extended movies

## Data availability

The single-cell RNA sequencing data reanalysed in this study are publicly available from the Gene Expression Omnibus under accession GSE156320 (SuperSeries subset GSE156319) and from the Single Cell Portal, as released by González-Loyola et al.^33^. No new sequencing data were generated in this study. Source data underlying all graphs, together with uncropped western blot images, are provided with this paper. All other data supporting the findings of this study are available from the corresponding authors upon reasonable request.

## Code availability

All image analysis scripts, including the Fiji/Groovy script for quantification of vessel contractility and the Ve-cadherin junction classification pipeline, will be available on Github upon publication.

## Use of AI tools

Manuscript text was drafted with assistance from Claude (Anthropic) and Biomni (Phylo, https://phylo.ai), an AI-assisted scientific research assistant. All scientific decisions, data interpretation, and final content were made by and verified by the authors, who take full responsibility for the accuracy and integrity of the work. No generative AI–produced images are included in the published figures.

## Acknowledgements

We would like to thank the EPFL Facilities (BioImaging and Optics Core Facility, Center of PhenoGenomics and Histology Core Facility) all the members of the F.G.v.d.G. lab for discussions and suggestions and Dr Stephen H. Leppla and Dr. Raimund Wagener, Cologne for kindly providing us PA toxin and PA antibody, and Col6a3 and col6a6 antibodies respectively. This work was performed in the laboratory of Gisou van der Goot, awarded Gold Certification under the laboratory Efficiency Assessment Framework (LEAF) 2026, reflecting the implementation of sustainable laboratory practices.

## Author contributions Statement

Conceptualization, L.B., S. M., A. C:, A. S.,T. P., G.V.D.G.; Investigation, L.B., S. M., S. B., A. C., B. K.,; Funding Acquisition, G.V.D.G.; Writing–Original Draft L. B., A. S.,T. P., G.V.D.G.; Writing–Review & Editing, L.A., N.B., L. B., A. S., T. P., G.V.D.G.;

**Extended Figure 1. CMG2 expression across mesenteric endothelial and stromal cell populations. Related to Figure 1**.

**(a)** Dot plot showing the expression of *Antxr2* (*Cmg2*) and selected marker genes across lymphatic endothelial (LECs), blood endothelial (BECs) and stromal cell populations from a published mouse mesentery scRNA-seq dataset^33^. Dot size represents the percentage of cells expressing each gene, and color indicates scaled mean expression.

**Extended Figure 2. CMG2 deficiency does not alter VEGFC or VEGFR3 expression in mouse tissues. Related to Figure 1**.

**(a,b)** Representative Western blots of CMG2, VEGFR3 and VEGFC in (a) lung and (b) duodenum lysates from *Cmg2*WT and KO mice.
**(c)** Relative mRNA expression of *Vegfr3* and *Vegfc* in duodenum from *Cmg2* WT and KO mice. At least five mice per genotype. Data are presented as mean ± SEM.

**Extended Figure 3. CMG2 deficiency alters intestinal lacteal architecture without affecting villus morphology or surrounding smooth muscle organization. Related to Figure 2**.

**(a)** Representative whole-mount staining of duodenum, jejunum and ileum villi from adult *Cmg2* WT and KO mice for LYVE1 (magenta) and DAPI (cyan). Scale bars, 100 µm; magnifications, 20 µm.
**(b–d)** Quantification of (b) lacteal length relative to villus length, (c) lacteal diameter and (d) villus diameter in duodenum, jejunum and ileum. At least four mice per genotype and 30 measurements per mouse.
**(e,f)** Representative whole-mount staining of intestinal villi from *Cmg2* WT and KO mice for LYVE1 (magenta), α-smooth muscle actin (αSMA, cyan) and DAPI (blue), showing preserved smooth muscle fiber organization and alignment around lacteals. Scale bars, 10 µm (e) and 100 µm (f).

**Extended Figure 4. CMG2 deficiency does not impair adult lymphatic valve function or induce local collagen VI accumulation around popliteal vessels. Related to Figure 3**.

**(a)** Representative intravital images of PROX1-mOrange-positive lymphatic valves and corresponding projected kymographs in control and *Cmg2* KO mice. White arrows indicate valve closure events.
**(b)** Quantification of valve closure frequency (events/min). Twenty-eight valves from 10 mice per genotype.
**(c)** Representative whole-mount immunostaining of popliteal collecting lymphatic vessels from control and *Cmg2* KO mice for PROX1 and collagen VI. Scale bars, 50 µm.

**Extended Figure 5. Overall architecture of ear lymphatic network is not affected by CMG2 deficiency4. Related to Figure 4**.

**(a)** Representative images of whole-mount immunostaining of Lyve1+ lypmatic vessels (Cyan) and CD31+ blood vessels (Magenta) and Ve-cadherin junctions (Black) in control mice. Right panel show magnification of 3 different lymphatic structures : capillaries ( Lyve1 High, button junctions), valve and collecting vessels ( Lyve1 neg, zipper junctions).
**(b)** Representative mice ear whole-mount immunostaining of lymphatic vessels from control and *Cmg2* KO mice for Lyve1. Scale bars, 50 µm.
**(c-d)** Quantification of branchpoint (c) and blind-ended lymphatic vessels (d) per mm2 in Cmg2 WT and Cmg2 KO mice ear. Each triangle is the mean of one mice and n= at least 8 mice per genotype.

**Extended Figure 6. HFS-associated CMG2 variants impair collagen VI homeostasis but differentially affect lymphatic endothelial junction organization. Related to Figure 4**.

**(a)** Representative Sirius Red staining of uterine sections from *Cmg2* WT, KO, C218R and W396L mice. Scale bars, 100 µm.
**(b)** Representative immunofluorescence staining of collagen VI α3 (magenta) and α6 (green) chains in tibialis anterior muscle cross-sections from 8-month-old *Cmg2* WT, C218R and W396L mice. Scale bar, 50 µm.
**(c,d)** Quantification of the percentage of thresholded area positive for (c) collagen VI α3 and (d) collagen VI α6 staining. Three mice per genotype.
**(e)** Representative whole-mount VE-cadherin staining (grayscale) of lymphatic valves, collecting lymphatic vessels and blood vessels in mouse ears from *Cmg2* WT, KO, C218R and W396L mice. Scale bars, 10 µm.

**Extended Figure 7. Automated quantification of lymphatic endothelial junctions and sex-dependent analysis of collecting vessel function. Related to Figures 3 and 4**.

**(a)** Schematic representation of the automated VE-cadherin junction classification pipeline. Confocal z-stacks of mouse ear whole mounts stained for LYVE1, CD31 and VE-cadherin were projected and deconvolved, followed by pixel-based segmentation and object classification of VE-cadherin junctions into button, zipper and intermediate categories.
**(b)** Comparison of popliteal collecting vessel contraction amplitude (µm), vessel diameter (µm) and ejection fraction (%) between male and female control mice.
**(c)** Quantification of contraction amplitude (µm), vessel diameter (µm) and ejection fraction (%) in WT, male *Cmg2* KO and female *Cmg2* KO mice.

## Extended Video Legends

**Extended Video 1. Efficient lymphatic drainage in a Cmg2 WT mouse.** Representative intravital microlymphangiography showing rapid filling of the popliteal collecting lymphatic vessel following intradermal injection of FITC-dextran (2,000 kDa) into the footpad, in the absence of mechanical stimulation. FITC-dextran fluorescence is shown in grayscale. Scale bar, 100 µm.

**Extended Video 2. Impaired lymphatic drainage in a Cmg2 KO mouse.** Representative intravital microlymphangiography showing the absence of detectable FITC-dextran fluorescence in the popliteal collecting lymphatic vessel between 20 and 30 min after intradermal injection into the footpad, in the absence of mechanical stimulation. FITC-dextran fluorescence is displayed in grayscale. Scale bar, 100 µm.

**Extended Video 3. Collecting lymphatic vessel contractility in a Cmg2 WT mouse.**

Representative intravital time-lapse fluorescence imaging of a popliteal collecting lymphatic vessel following mechanical stimulation of the footpad to facilitate FITC-dextran uptake, showing rhythmic vessel contractions. FITC-dextran fluorescence is shown in grayscale. Scale bar, 100 µm.

**Extended Video 4. Collecting lymphatic vessel contractility in a Cmg2 WT mouse.**

Additional representative intravital time-lapse fluorescence imaging of a popliteal collecting lymphatic vessel following mechanical stimulation of the footpad, illustrating rhythmic vessel contractions. FITC-dextran fluorescence is shown in grayscale. Scale bar, 100 µm.

**Extended Video 5. Impaired collecting lymphatic vessel contractility in a Cmg2 KO mouse.**

Representative intravital time-lapse fluorescence imaging of a popliteal collecting lymphatic vessel following mechanical stimulation of the footpad to facilitate FITC-dextran uptake, showing vessel dilatation and severely attenuated contractile activity. FITC-dextran fluorescence is shown in grayscale. Scale bar, 100 µm.

**Extended Video 6. Lymphatic valve dynamics in a Cmg2 WT mouse.** Representative intravital time-lapse fluorescence imaging of a lymphatic valve in a Cmg2 WT;Prox1-mOrange2 reporter mouse, showing dynamic valve opening and closure. FITC-dextran fluorescence (green) visualizes lymphatic tracer transport, while PROX1-mOrange2 fluorescence (red) delineates the lymphatic valve leaflets. Scale bar, 100 µm.

**Extended Video 7. Preserved lymphatic valve dynamics in a Cmg2 KO mouse.** Representative intravital time-lapse fluorescence imaging of a lymphatic valve in a Cmg2 KO;Prox1-mOrange2 reporter mouse, showing preserved valve opening and closure despite CMG2 deficiency. FITC-dextran fluorescence (green) visualizes lymphatic tracer transport, while PROX1-mOrange2 fluorescence (red) delineates the lymphatic valve leaflets. Scale bar, 100 µm.

**Extended Video 8. Collecting lymphatic vessel contractility in a Col6a1 KO mouse.**

Representative intravital microlymphangiography showing preserved rhythmic contractions of the popliteal collecting lymphatic vessel following FITC-dextran uptake. FITC-dextran fluorescence is shown in grayscale. Scale bar, 100 µm.

**Extended Video 9. Impaired collecting lymphatic vessel contractility in a Cmg2;Col6a1 double-knockout mouse.**

Representative intravital microlymphangiography showing vessel dilatation and severely attenuated contractile activity despite genetic ablation of collagen VI. FITC-dextran fluorescence is shown in grayscale. Scale bar, 100 µm.

**Extended Video 10. Impaired collecting lymphatic vessel contractility following Cmg2 deletion in the LYVE1 lineage.**

Representative intravital microlymphangiography of a popliteal collecting lymphatic vessel in a Lyve1ΔCmg2 mouse, showing vessel dilatation and markedly reduced contractile activity. FITC-dextran fluorescence is shown in grayscale. Scale bar, 100 µm.

