## Extended Figures for "CMG2 links extracellular sensing to cytoskeletal control of lymphatic capillary junctions"

Extended Figure 1:
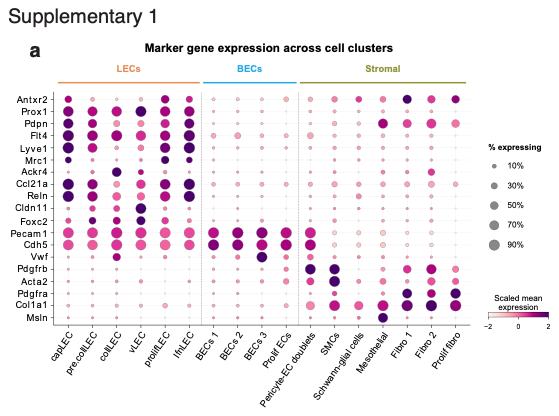

Extended Figure 2:
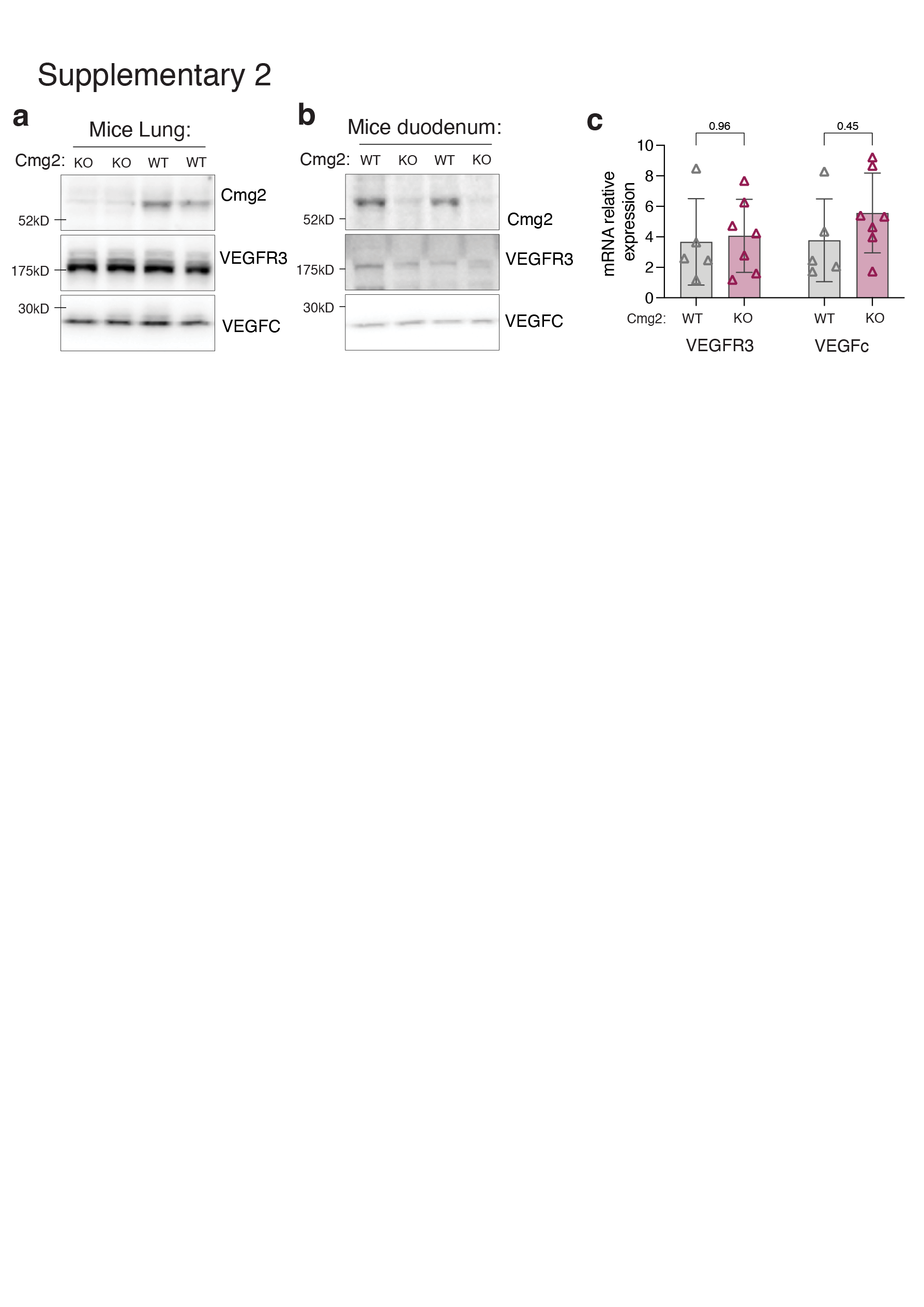

Extended Figure 3:
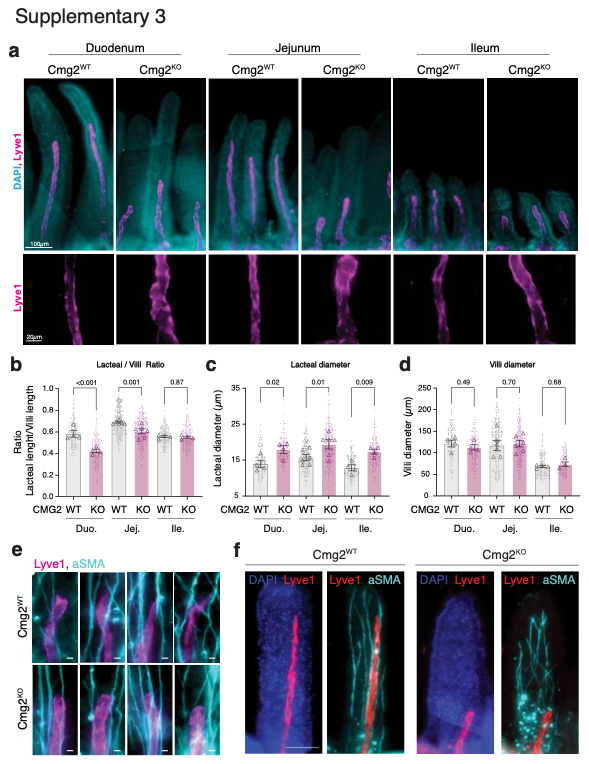

Extended Figure 4:
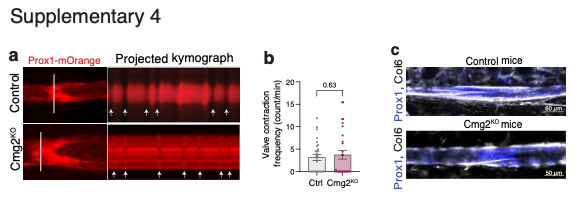

Extended Figure 5:
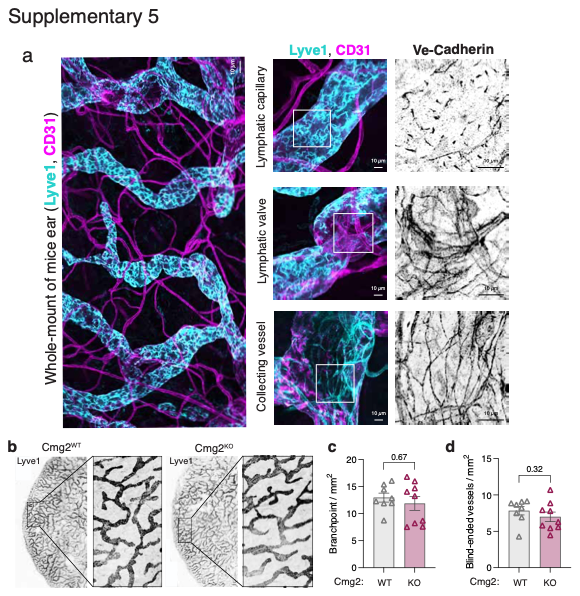

Extended Figure 6:
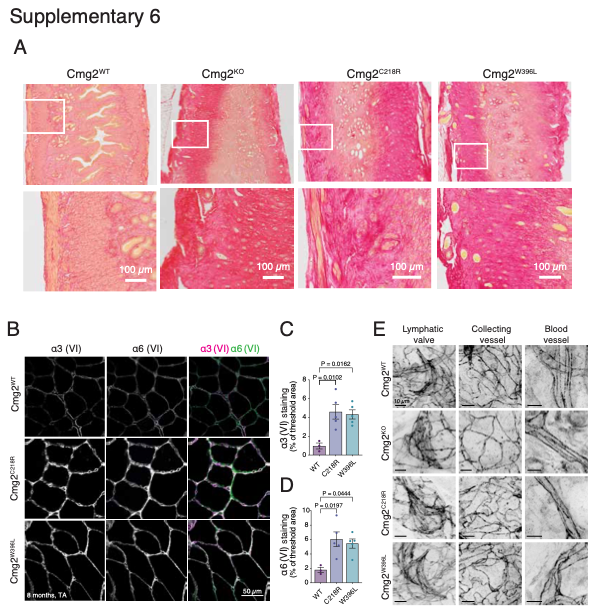

Extended Figure 7:

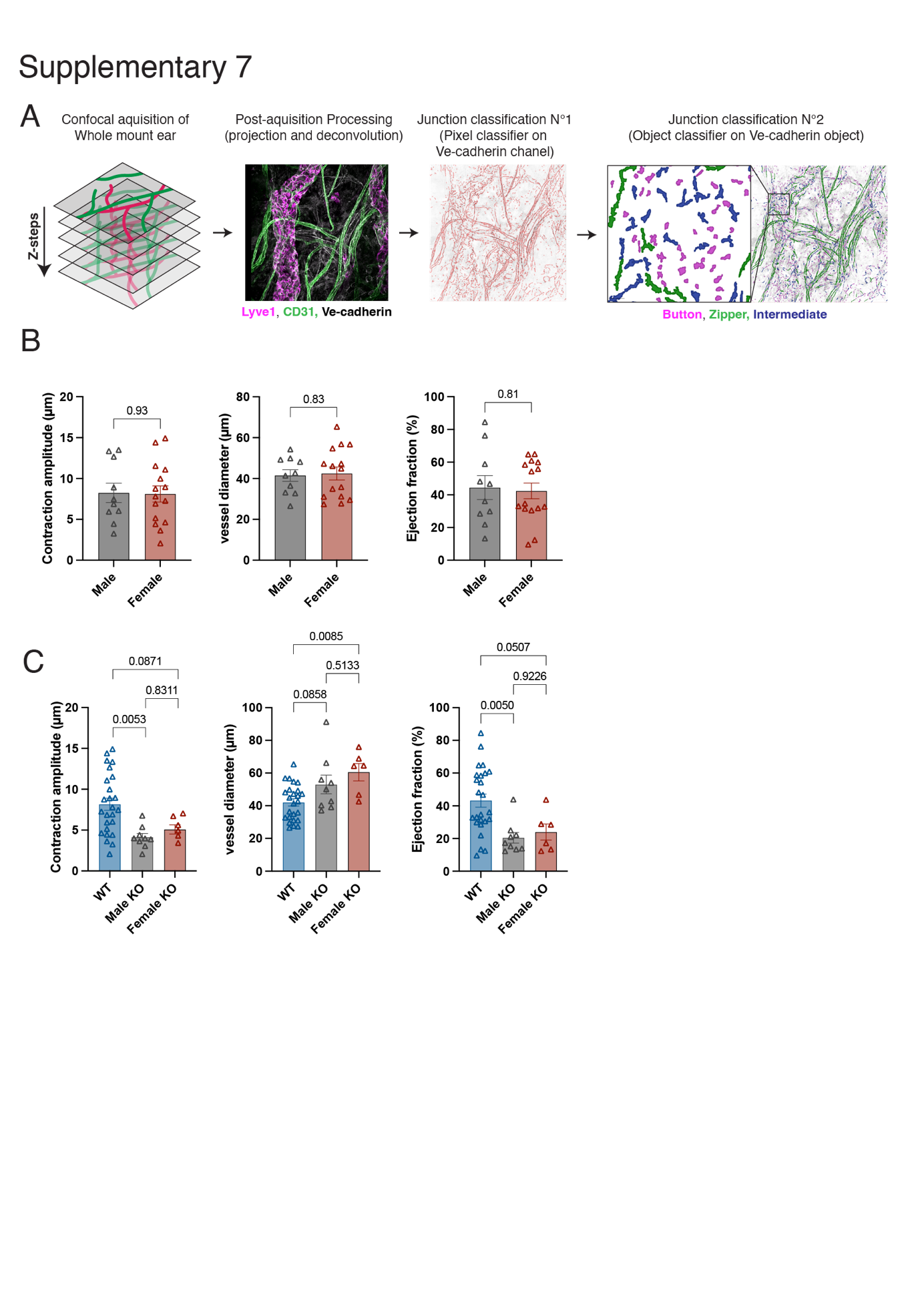
